# GeneFacet: Contextual gene representations in heterogeneous biological graphs

**DOI:** 10.64898/2026.12.15.774177

**Authors:** Jose L. Mellina-Andreu, Alejandro Cisterna-Garcia, Juan A. Botia

**Affiliations:** Department of Information and Communication Engineering, University of Murcia, Murcia, 30100, Spain; Department of Health Sciences and Technology (DHEST), ETH Zurich, Zürich, 8092, Switzerland

**Keywords:** context-aware representation, heterogeneous graph neural network, gene embedding, Gene Ontology, gene prioritization, cross-attention

## Abstract

Gene prioritization depends on the disease, tissue, or pathway under study, yet reusable gene embeddings still summarize each gene with a single fixed vector. We introduce *GeneFacet*, a two-stage framework that combines heterogeneous graph learning with query-time cross-attention. First, a graph backbone integrates Gene Ontology (GO) annotations with tissue and cell-type expression for 16,922 genes. With the backbone frozen, a shared attention head then re-embeds every gene given a set of context nodes (supplied directly by the user or derived automatically from seed genes), avoiding per-query retraining. Conditioning on seed-derived context outperformed the static backbone in every evaluation. It raised mean Recall@100 on curated disease gene panels from Genomics England at every seed-set size (from 0.052 to 0.078 with five seeds), beat the static model in 6 of 7 resources on a large gene-set benchmark, and improved both masked GO annotation recovery and prospective retrieval of newly curated genes (4 of 19 targets in the top 500, against 1 without context). Compared with exported embeddings from other learned models, *GeneFacet* was the most accurate on curated disease and phenotype sets (GenCC, Orphanet, and HPO), whereas expression-trained single-cell embeddings were stronger on variant- and association-derived sets, and direct GO-semantic similarity remained a strong reference for GO-defined retrieval. *GeneFacet* shows that a single frozen biological graph can be adapted to different prioritization tasks at query time without retraining, and points to where graph-based, single-cell, and ontology-based representations are each most useful.

## 1. Introduction

Gene prioritization aims to identify and rank genes according to their relevance to a specific biological question, such as a disease or a phenotype (Moreau and Tranchevent, 2012). In its most common form, the question is specified by a small set of genes already known to be involved, the *seed genes*, and every other gene is a *candidate* that is ranked by how strongly it relates to them; the top of the ranking is then prioritized for experimental or clinical follow-up. We call the seed genes, together with any additional information that specifies the question, the *query*. Candidate genes may be related to the seeds through shared molecular processes, tissue or cell-type specificity, disease mechanisms, or a combination of these factors, and which of these relationships matters depends on the query. For example, pleiotropic DNA-damage genes such as *TP53, BRCA1*, and *ATM* participate in both double-strand break repair and intrinsic apoptosis, so the most relevant candidates depend on which biological facet is under investigation. Integrating heterogeneous functional evidence is therefore central to candidate gene analysis (Moreau and Tranchevent, 2012). A common way to do so is through a *gene representation*: a numerical vector per gene, learned from biological data, in which related genes lie close together, so that candidates can be ranked by their similarity to the seeds. Ideally, such a representation would retain all this evidence while letting the query decide which relationships guide the ranking.

Most reusable gene representations provide one fixed vector per gene. Examples are random-walk embeddings such as Node2Vec (Grover and Leskovec, 2016), ontology embeddings such as Onto2Vec (Smaili et al., 2018), co-expression embeddings such as Gene2Vec (Du et al., 2019), and gene-level features from protein language and single-cell foundation models (Lin et al., 2023; Theodoris et al., 2023; Cui et al., 2024). Single-cell foundation models can produce contextual outputs within their own workflows. However, once gene vectors are exported as an embedding table, their geometry no longer depends on the query. Context-specific foundation models address this limitation by learning a representation mapping for each specific biological context (Liu et al., 2024; Li et al., 2024; Sheinin et al., 2025).

We propose GeneFacet, a framework that integrates diverse biological data to learn gene representations tailored to specific research questions. To achieve this, a heterogeneous graph neural network (GNN) integrates GO annotations, ontology structure, tissue-level expression, single-cell expression data, and gene attributes. A cross-attention head then re-embeds every gene given selected GO, tissue or cell-type nodes, so that candidates are compared in a query-specific space. The backbone stays frozen, and its global embeddings are precomputed once as a fixed encoding shared by all queries. The main contributions of this new foundation model proposal are:

1. an architecture that pairs a frozen heterogeneous backbone with a shared cross-attention head accepting any user-specified or algorithmically constructed combination of GO, tissue, and cell-type nodes as query tokens;
2. an optional automatic query builder for the standard seed-only prioritization setting: when the user does not supply a context manually, it derives context tokens from the seed genes by identifying statistically over-represented GO terms and enriched cell types (enrichment analysis).

We evaluate GeneFacet as a gene prioritization method in four settings: retrieving the remaining genes of Genomics England diagnostic panels from a few of their genes; a similar task on 13,571 gene sets from seven public disease, phenotype and variant resources; recovering GO annotations that were removed from the graph before training; and ranking genes that were added to the panels only after the graph was built. Throughout, we compare GeneFacet with (1) its own backbone without conditioning, to assess the value added by context; (2) six widely used gene representations, including the exported embedding tables of state-of-the-art single-cell and protein foundation models; and (3) GO-semantic similarity, a reference that reads the ontology directly. The model and the experiments are available on this repository.

## 2. Related work

Network-based gene prioritization commonly relies on guilt by association: candidate genes that are close, in a biological network, to the seed genes of a disease are ranked as the most likely to be involved in it (Moreau and Tranchevent, 2012). The principle works because disease genes tend to form connected functional modules in the protein interaction network (Ghiassian et al., 2015). Combining relations of different types, such as physical interactions, shared pathways, co-expression or functional annotation, strengthens this signal, because each type captures a different way in which two genes can be related. For example, DiGI (Tran et al., 2020) integrates several gene networks built from different data sources into one heterogeneous network and ranks candidates with graph node kernels. More recently, graph neural networks (GNNs) have been used to learn such rankings directly from graph-structured data; for instance, XGDAG (Mastropietro et al., 2023) trains a GNN on a protein interaction network annotated with known gene–disease associations and explains its predictions.

A classic, training-free alternative to network propagation is to score candidate genes directly from curated functional ontologies using semantic similarity. In particular, Resnik and Lin similarities measure the functional relatedness of two genes from the information content of their shared ancestors in the Gene Ontology (GO) hierarchy (Resnik, 1995; Lin, 1998). Because they exploit the curated ontology directly without learning a vector space, we include Resnik and Lin in our evaluation benchmarks (Sections 3.6 and 4) as strong, ontology-grounded reference baselines. By construction, however, ontology-only similarity measures cannot incorporate bulk tissue or single-cell expression evidence.

Integrating ontology annotations with expression atlases provides complementary biological context that neither modality captures alone. GO describes molecular functions, biological processes and cellular components (The Gene Ontology Consortium, 2026); GTEx provides bulk tissue-resolved expression in control donors (The GTEx Consortium, 2020); and Tabula Sapiens supplies single-cell expression across human tissues (The Tabula Sapiens Consortium, 2022). Representation-learning architectures offer natural building blocks to combine these resources in a single model: GraphSAGE (Hamilton et al., 2017) and edge-aware graph-transformer operators (Shi et al., 2021) encode heterogeneous, weighted graph relations, while cross-attention (Vaswani et al., 2017) allows one set of entities (genes) to be conditioned on another (context nodes) after encoding.

Building on similar multi-modal biological data, several recent methods learn gene or protein representations that vary with biological context, typically a tissue or a cell type. CONE learns embeddings of the interactome (the physical protein–protein interaction network) conditioned on biological contexts through contextualized graph attention and random walks (Liu et al., 2024). PINNACLE integrates protein interactions, single-cell expression and tissue organization to produce one protein representation per cell-type context (Li et al., 2024). scGraph2Vec learns tissue-specific gene embeddings from interaction networks and single-cell data (Lin and Jia, 2024), scNET jointly models genes and cells from expression and protein interactions (Sheinin et al., 2025), and the Mahi preprint combines tissue-specific network learning with multimodal gene features (Aggarwal et al., 2026).

Although these methods also produce context-dependent representations, they solve a different problem and cannot serve as direct baselines for two reasons. First, their contexts are fixed ahead of training as a closed catalogue (for example, one embedding per cell type in a single-cell atlas), and each gene receives a separate vector for each entry in that catalogue. GeneFacet instead constructs a query-specific context at inference time from any combination of GO terms, tissues and cell types, either supplied directly by the user or inferred from seed genes (formalized in Section 3.1). For instance, prioritizing candidate genes for Parkinson’s disease from known seeds such as *PINK1, PRKN, PARK7, LRRK2* and *SNCA* involves a combination of processes and cell types (such as mitophagy, dopamine secretion and relevant neuronal cell types; Fig. 1B) rather than a single pre-listed context; evaluating a fixed-context model on diverse disease gene sets would require manually assigning every query to one entry in its predefined list, which does not exist for many multi-pathway queries. Second, those systems are trained on different inputs (primarily protein interaction networks) and different gene universes, so comparing retrieval scores would confound the effect of conditioning with differences in the underlying data. To isolate the contribution of query-time conditioning cleanly, we compare GeneFacet with its own unconditioned backbone (which shares all inputs), with widely used static gene embeddings scored by the same protocol, and with Resnik and Lin GO-semantic similarity.

**Figure 1:**
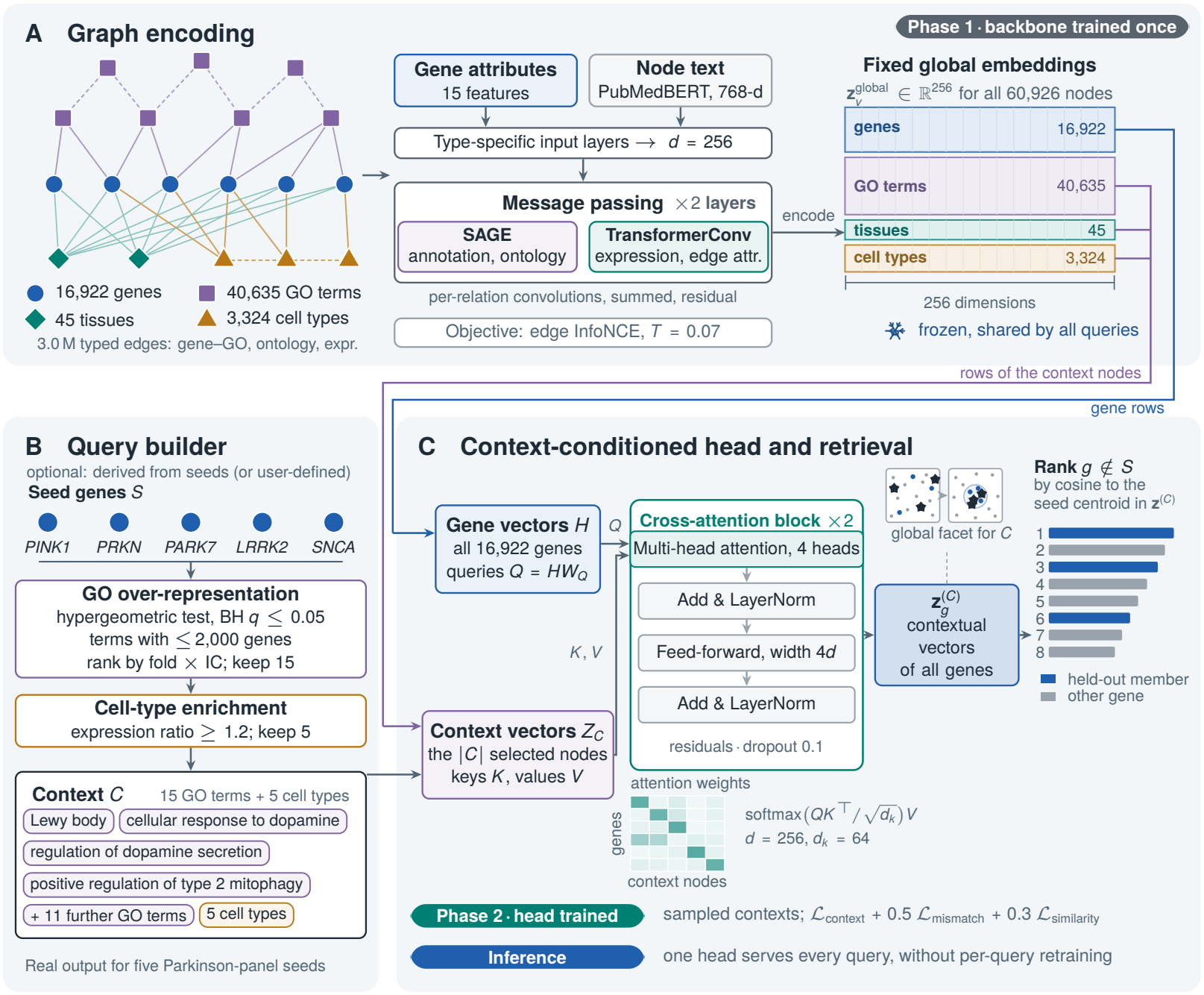
GeneFacet architecture and workflow. (A) In phase 1, a heterogeneous graph neural network encodes genes, GO terms, tissues and cell types from 15 gene attributes, 768-dimensional PubMedBERT node text encodings and 3.0 million typed edges (spanning gene–GO annotations, ontology hierarchies and weighted tissue and cell-type expression with abundance and specificity attributes); the resulting global embeddings are computed once and stored as a fixed encoding. (B) A query context *C* can be specified manually from any graph context nodes or, in seed-only retrieval, derived automatically from the seed genes by GO over-representation and cell-type enrichment (shown for five Parkinson-panel seeds; four of the 15 selected GO terms are named). (C) A shared cross-attention head re-embeds every gene, with gene vectors as queries and the fixed backbone vectors of the context nodes as keys and values, and candidates are ranked by cosine similarity to the seed centroid. The head is trained in phase 2 with the backbone frozen and serves every query without retraining. The embedding views and the ranking in (C) are schematic.

## 3. Materials and methods

### 3.1 Problem formulation

#### Gene prioritization as ranking

Biological knowledge about genes is encoded in a *heterogeneous graph* G = (*V, E*), that is, a graph with several types of nodes and edges. Its nodes *V* = *V*_gene_ ∪ *V*_GO_ ∪ *V*_tissue_ ∪ *V*_cell_ are genes, GO terms, tissues and cell types, and each edge has a relation type, such as “gene annotated to GO term” or “gene expressed in tissue” (Section 3.2). A prioritization query starts from a set of seed genes *S* ⊂ *V*_gene_ known to be related to a biological question. The task is to assign a score *s*(*g* | *S*) to every candidate gene *g* ∈ *V*_gene_ \ *S*, so that sorting the candidates by decreasing score places genes related to the same question at the top. To measure how well this is done, a known gene set *G*^*^, for example the genes of a diagnostic panel, is split into seeds *S* and held-out genes *H* = *G*^*^ \ *S*; a method sees only *S* and is better the higher it ranks the genes of *H* (Section 3.6).

#### Queries and contexts

The same seed genes can be related through different biological aspects, such as a shared process, a tissue or a cell type. GeneFacet makes the relevant aspect an explicit, user-controllable input, the *context C* ⊆ *V*_GO_ ∪ *V*_tissue_ ∪ *V*_cell_, a non-empty set of GO-term, tissue and cell-type nodes of the graph. A *query* is the pair *q* = (*S, C*), and the score becomes *s*(*g* | *S, C*). Crucially, a given seed set *S* does not correspond to a single fixed context: a user can pair the same *S* with different manually chosen contexts to probe distinct biological hypotheses. For example, given pleiotropic DNA-damage-response seeds such as *TP53, BRCA1, ATM, CHEK2* and *ABL1*, supplying a homologous-recombination repair context *C*_1_ steers the ranking toward DNA-repair factors, whereas supplying an intrinsic-apoptosis context *C*_2_ steers it toward apoptotic regulators; conversely, supplying an unrelated context *C*^*′*^ (such as blood coagulation) in which the seeds share no functional link weakens facet-specific retrieval without blindly promoting coagulation genes (illustrated in Section 4.2). When no explicit context is supplied, as in standard seed-only gene-set retrieval benchmarks, GeneFacet provides an optional automatic query builder that derives *C* from *S* by enrichment analysis (Section 3.5). In our experiments we use both modes: direct explicit contexts (*C* = {*t}* in annotation recovery and manual *C*_1_, *C*_2_, *C*^*′*^ in Section 4.2) as well as automatically derived contexts in the multi-source and retrospective gene-set benchmarks.

#### Model

GeneFacet computes the score with a model of two parts. The first, the *backbone f*_*θ*_, is a graph neural network with parameters *θ* that maps every node *v* ∈ *V* to a *d*-dimensional vector 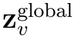. We call it the *global* embedding because it is computed once and does not depend on the query. The second, the *contextual head h*_*ϕ*_, is a cross-attention network with parameters *ϕ* that takes the global embedding of a gene and the global embeddings of the context nodes and returns a *contextual* embedding 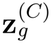 of the gene. Candidates are then scored by their cosine similarity to the mean contextual embedding of the seeds (Section 3.5). Both parts are described in Section 3.3.

#### Learning

The parameters are obtained by solving two optimization problems in sequence (Section 3.4):

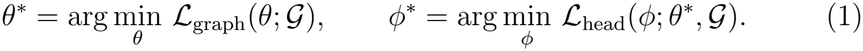

The first objective trains the backbone to distinguish the observed edges of G from random node pairs. The second keeps the backbone fixed at *θ*^*^ and trains the head so that, for a randomly sampled context, genes annotated to that context end up close to each other and far from other genes. Neither objective uses disease gene sets, so the gene sets used for evaluation are never seen during training.

#### Evaluation setting

All genes, including those that are later held out, are nodes of G during training, together with their annotations and expression edges; what is hidden is only their membership in the gene set being evaluated. In machine-learning terms the setting is *transductive*: the entities to be ranked are seen during training, but the labels used for evaluation are not. Annotation recovery (Section 3.6) removes part of this information by deleting GO annotations from the graph before training, and retrospective validation tests genes whose panel membership was curated after the graph was built.

### 3.2 Biomedical knowledge graph

GeneFacet is trained on a biomedical knowledge graph, a heterogeneous graph (Section 3.1) that integrates three sources of gene information: functional annotations from the Gene Ontology (The Gene Ontology Consortium, 2026), bulk tissue expression from GTEx v11 (The GTEx Consortium, 2020), and single-cell expression from Tabula Sapiens, an atlas of human cells annotated with Cell Ontology cell types (The Tabula Sapiens Consortium, 2022). The graph contains 16,922 gene, 40,635 GO-term, 45 tissue and 3,324 cell-type nodes. Because the gnomAD v4.1 constraint release used here covers autosomes only and the sources were joined by gene symbol, X- and Y-linked genes and genes renamed between releases (for example *GBA1* ) have no node in the graph. Gene nodes carry 15 standardized features: ten gnomAD constraint metrics (Karczewski et al., 2020) (observed/expected ratios, their upper confidence bounds and *z*-scores for loss-of-function, missense and synonymous variants, and pLI) and five Ensembl attributes (gene length, number of overlapping genes, transcripts, exon junctions and intronic length). GO terms, GTEx tissues and Cell Ontology cell types receive as input features fixed (not fine-tuned) 768-dimensional `NeuML/pubmedbert-base-embeddings` encodings of their names and definitions. A gene is linked to every GTEx v11 tissue in which its median TPM is positive and to every Tabula Sapiens cell type (at least ten cells) with non-zero mean expression. Each expression edge carries log(1 + expression) and the gene’s specificity *τ* across tissues or cell types, so the second attribute describes the gene rather than the individual edge.

Evaluation uses *gene sets*, lists of genes that a public resource associates with the same disease, phenotype or trait, so that each set provides a known answer against which a ranking can be checked (Section 3.6). They come from seven resources: Genomics England diagnostic panels, the Human Phenotype Ontology (HPO), the genome-wide association study (GWAS) Catalog, phenome-wide association study (PheWAS) gene sets, ClinVar, Orphanet and the Gene Curation Coalition (GenCC) (Martin et al., 2019; Köhler et al., 2021; Sollis et al., 2023; Denny et al., 2010; Landrum et al., 2018; Weinreich et al., 2008; DiStefano et al., 2022). Genes absent from the graph have no node representation and cannot serve either as seeds or as representable candidates in the graph-based models; retaining them in the held-out target sets and assigning them bottom ranks would uniformly cap the maximum achievable recall of every method without reflecting ranking quality. We therefore restrict each benchmark gene set to the 16,922-gene universe of G; depending on the resource, excluded genes account for 1–6% of set members (Suppl. Table S1). Gene sets with 5–500 graph genes are included; GWAS sets additionally require 10–200 genes and association *p <* 5 *×* 10^−8^.

### 3.3 Global and contextual gene representations

Figure 1 summarizes the architecture and query-time workflow. The backbone *f*_*θ*_ encodes the graph G and its node input features **x** into a matrix of global embeddings for all nodes; for each node *v* ∈ *V*, its global embedding is

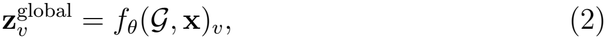

where the subscript *v* indexes the output vector produced by *f*_*θ*_ for node *v*. Node-type-specific input layers map the 15 gene features and the 768-dimensional text features to *d* = 256 dimensions (two linear layers with layer normalization and GELU). Two heterogeneous message-passing layers with residual connections follow; each relation has its own convolution and the messages arriving at a node type are added. Unweighted relations use GraphSAGE aggregation (Hamilton et al., 2017), and the weighted expression relations use four-head graph-transformer convolutions (TransformerConv; Shi et al., 2021) with edge attributes. For a non-empty context *C*, the contextual head returns

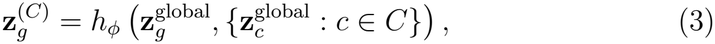

where 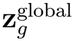 is the fixed global embedding of gene *g* ∈ *V*_gene_ and 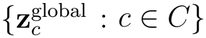 is the set of fixed global embeddings of the context nodes in *C*. The head consists of two cross-attention blocks, each with four attention heads, residual connections, layer normalization, a feed-forward layer of width 4*d* and dropout 0.1. For a single attention head of one block, let 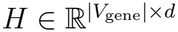 hold the current gene representations and *Z*_*C*_ ∈ ℝ^|*C*|*×d*^ hold the fixed context-node embeddings from the backbone. The update is based on

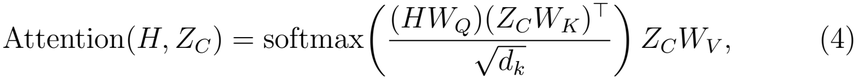

where 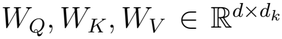 are learned projection matrices and *d*_*k*_ = 64. Genes supply the queries and context nodes the keys and values. Context embeddings carry what the backbone learned through typed relations and are concatenated without type embeddings or gates, so the same parameters accept any non-empty combination of context types.

### 3.4 Model Training

Training proceeds in two phases, both with contrastive objectives. A contrastive loss does not need explicit labels: it is computed from pairs of items that should be similar (positives) and items that should not (negatives), and it decreases when each item is closer to its positive than to its negatives. We use the InfoNCE form (van den Oord et al., 2018), which treats this as identifying the positive among the negatives with a softmax over similarities. In Phase 1 the positives are the observed edges of the graph: for an edge (*u, v*), the embedding of *u* should be closer to that of its true neighbour *v* than to those of *M* = 64 nodes *v*_1_, …, *v*_*M*_ drawn uniformly from the same node type as *v*,

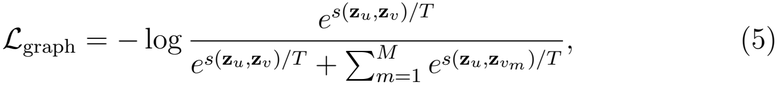

averaged over edges, where *s*(·, ·) is cosine similarity and *T* = 0.07 a temperature. Minimizing it pulls connected nodes together and pushes unconnected ones apart. In each of 100 epochs, up to 4,096 observed edges are sampled from each relation. Optimization uses AdamW (learning rate 10^−3^, weight decay 10^−5^) with cosine annealing, and the final checkpoint is evaluated.

In phase 2 the backbone is frozen and its node embeddings are precomputed and held fixed, and the same contrastive principle is applied to contexts instead of edges: genes that share a sampled context are the positives. Each of 200 epochs samples 128 contexts with 1–10 tissues, 3–20 cell types and 5–50 GO terms, the terms being randomly and uniformly drawn from those annotated to genes expressed in the sampled tissues or cell types. For the InfoNCE loss, the set of positives *P* of a context are the genes that are both annotated to one of its GO terms and expressed in one of its tissues or cell types (contexts with fewer than three positives are resampled); 64 genes outside this set are sampled as negatives *N* . Because most genes are expressed in most tissues (a sampled set of tissues alone covers about 96% of the gene universe), the expression condition removes almost no genes and the positives are in practice defined by the GO terms. With *s*(·, ·) the cosine similarity and 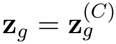, the loss is

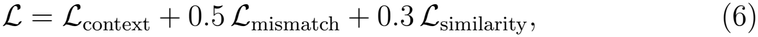

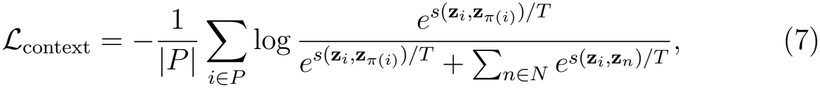

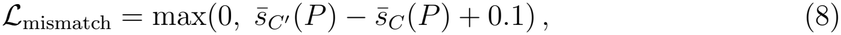

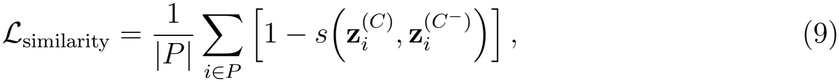

where *π* is a random permutation of *P, T* = 0.07, 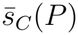 is the mean pairwise cosine similarity of the positives’ representations under *C, C*^*′*^ is an independently sampled context and *C*^−^ is *C* without one tissue (or, for a single tissue, without one cell type). ℒ_context_ drives retrieval; the two auxiliary terms ask the head to separate matched from unmatched contexts and to be robust to small context changes. Optimization uses AdamW (learning rate 10^−4^, weight decay 10^−5^) with cosine annealing. Both phases are supervised by graph relations only; no disease gene set is used in training. Besides the primary checkpoint, the full model was trained three more times with random seeds 1, 2 and 3.

### 3.5 Query construction and scoring

GeneFacet accepts any non-empty context *C* ⊆ *V*_GO_ ∪ *V*_tissue_ ∪ *V*_cell_ supplied directly by the user, for instance a single target term *C* = {*t}* in annotation recovery (Section 3.6) or a manually chosen set of pathway and cell-type nodes to probe a specific hypothesis (Section 4.2). For the common seed-only gene-set retrieval setting, where only seed genes *S* are provided, we also introduce an optional automatic query builder that derives *C* from *S* by enrichment analysis. A simpler automatic alternative would be to take the union of all GO terms and cell types associated with any seed. That union, however, is dominated by broad terms shared by many genes and by terms unique to a single seed, neither of which captures what the seeds have in common, and it grows with the number of seeds. Enrichment analysis instead keeps only terms that are significantly over-represented among the seeds relative to all genes in the graph, linking the general knowledge encoded by the backbone to the seed set.

Because automatic context construction relies on over-representation analysis, seed-only queries inherit three well-known statistical biases of enrichment testing: (i) very small seed sets rarely reach statistical significance and therefore yield sparse or noisy contexts; (ii) large or heterogeneous seed sets readily trigger enrichment even when only a small subset of seeds drives the signal, potentially skewing *C* toward one sub-pathway; and (iii) enrichment depends strongly on how thoroughly the seed genes are annotated in GO, transferring literature and curation bias into *C*. These caveats apply specifically to automatic seed-only query construction and highlight why GeneFacet’s support for manually specified or user-refined contexts is valuable whenever seeds are scarce, heterogeneous or poorly annotated.

#### GO term selection

Given a query with *n* = |*S*| seed genes drawn from the *N* = 16,922 graph genes, the automatic builder constructs the functional part of *C* from *S* alone. We implement the exact one-sided hypergeometric test with Benjamini–Hochberg false-discovery-rate adjustment directly over the graph’s own gene–GO adjacency table rather than calling an external enrichment service. Doing so ensures that the background universe (*N* = 16,922) and annotation snapshot match the trained graph exactly, preventing annotation leakage in the masked-GO and retrospective evaluations, and keeps context construction deterministic and fast across tens of thousands of queries. Every GO term *t* directly annotated to *k*_*t*_ ≥ 2 seeds is tested given its total count *K*_*t*_ of annotated graph genes, and terms with adjusted *q* ≤ 0.05 are retained. If more than 200 terms pass this significance threshold, they are ordered by fold enrichment, (*k*_*t*_*/n*)*/*(*K*_*t*_*/N* ), and only the top 200 are kept to bound candidate processing. Very broad terms annotated to more than 2,000 genes are then discarded, and the remaining terms are ranked by

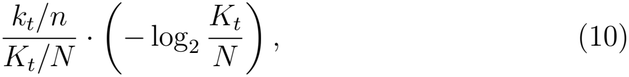

which weights each term’s fold enrichment by its annotation-based information content, − log_2_(*K*_*t*_*/N* ), favouring specific functional terms over generic ones. The top 15 terms form the GO context, with ties broken deterministically by *q*-value and then term index.

#### Cell-type selection and tissue exclusion

To complement functional annotations with cellular context, we next select enriched Tabula Sapiens cell types for the same seed set *S*. For each cell type *c*, let *w*_*gc*_ ≥ 0 denote the log-expression weight, log(1 + expression), on the edge connecting gene *g* to cell type *c* (with *w*_*gc*_ = 0 when no edge is present). We score cell type *c* by the ratio between its mean expression weight across the *n* = |*S*| seed genes and its mean expression weight across all *N* = 16,922 genes in the graph,

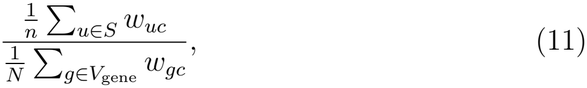

where *u* indexes the seed genes and *g* indexes the full gene universe. A ratio above 1 indicates that the seed genes are more strongly expressed in cell type *c* than expected for an average gene. We add up to the five highest-scoring cell types with a ratio of at least 1.2. Combining these GO and cell-type steps yields our default seed-only query builder, *IC-ORA+cell type*.

In contrast to cell types, bulk GTEx tissue tokens are not included by default in the automatic builder because adding them did not improve retrieval in our context-composition ablations (Suppl. Table S3), owing to the near-complete gene–tissue connectivity discussed in Section 5; tissue-only and cell-type-only queries are evaluated separately. If no GO term or cell type meets its threshold, the resulting context is empty and no contextual score is produced. With cell types enabled this never occurred in any benchmark, whereas the GO-only ablation is reported over the subset of queries that yield a non-empty context.

#### Sensitivity to query-builder hyperparameters

The automatic builder uses five default hyperparameters: the Benjamini–Hochberg significance threshold (*q* ≤ 0.05), the maximum GO term size (2,000 genes), the number of selected GO terms (15), the minimum cell-type expression ratio (1.2) and the maximum number of selected cell types (5). To verify that retrieval performance does not depend on fine-tuning these values, we performed a one-at-a-time sensitivity analysis spanning 14 alternative configurations in which a single hyperparameter was varied while holding the other four fixed (Suppl. Table S2). Across all 14 configurations, five-seed panel Recall@100 changed by at most about 0.03, the default configuration was not uniquely the highest scoring, and every configuration kept the contextual pipeline above its unconditioned global backbone.

#### Candidate scoring and mismatched-context control

Once the context *C* has been specified (either manually or via the query builder), GeneFacet computes the contextual embeddings 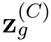 for all genes and scores every candidate gene *g* ∉ *S* by its cosine similarity to the contextual seed centroid,

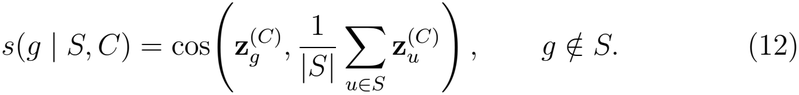

The unconditioned global backbone and all fixed reference embeddings are evaluated with the same centroid scorer applied to their *ℓ*_2_-normalized vectors. Held-out target genes never enter context construction. Finally, to verify that improvements stem from the relevance of the chosen context rather than from the learned cross-attention transformation alone, we evaluate a *mismatched control* that replaces the query context with five tissues outside the seeds’ five most expressed, 15 GO terms annotated to none of the seeds and five cell types outside the seeds’ top five, drawn with a fixed random seed per query.

### 3.6 Evaluation protocols and metrics

All evaluations follow the same *retrieval* protocol, which simulates gene prioritization on cases where the answer is known. A gene set is split at random into seed genes, which form the query, and held-out genes, which are hidden from the method. Each method ranks all candidate genes, that is, every gene in the graph except the seeds, and it performs well if the held-out genes appear near the top of that ranking. The protocol is applied in four settings, each comparing the contextual pipeline with its own global backbone.

*Panel retrieval* applies it to Genomics England diagnostic panels, with 5, 10 or 20 seed genes, at least two held-out genes, ten random splits per panel and the three independently trained checkpoints. Of the 16 panels in our snapshot, 14 have enough genes in the graph for 5 and 10 seeds (two panels have fewer than seven) and 9 have enough for 20 seeds; because the panels differ in difficulty, seed-set sizes are also compared on the 9 panels evaluable at every size. The *multi-source benchmark* evaluates 13,571 gene sets with a nominal 10% seed fraction (2–50 seeds, at least two held-out genes; 52% of the queries have two seeds) and ten splits on the primary checkpoint; a source-balanced subset of 314 sets repeats the comparison across the three checkpoints and with the GO-semantic references. *Annotation recovery* removes 20% of eligible gene–GO annotations before both stages are retrained. Each of three masks hides 9,325 gene–term edges across 922 GO terms, with at least ten retained and five hidden genes per term; the retained annotated genes are the seeds and the target term is the only context token.

*Retrospective validation* evaluates whether a model trained on a historical snapshot of biological knowledge can prioritize disease genes that were only added to diagnostic panels at a later date, preventing leakage from subsequent curation. To perform this evaluation, we use the version history of the Genomics England PanelApp panels (Martin et al., 2019). For each of the 16 panels, the reference version is the latest one released on or before 4 November 2024, the date of the GO annotation file used to build the graph, and its green (diagnostic-grade) genes are the seeds. The targets are fixed by later curation, not chosen by us. A *promotion* is a gene that is green now but was amber or red in the reference version, so its association was already under review. A *discovery* is a gene absent from the reference version that is now green, or amber with a PanelApp tag scheduling its promotion. Each scorer ranks all non-seed genes once per panel, with no retraining or tuning; tied scores receive mid-ranks. Well-annotated genes tend to rank highly under any GO-informed scorer, so chance is defined by annotation depth rather than by uniform ranking. For each target, a null pool contains every non-seed, non-target gene with a similar number of GO annotations (*±*20%, at least *±*1) that shares no GO term annotated to at most 1% of genes with the target. The number of targets in the top 500 is compared with 10,000 replicates in which every target is replaced by a random member of its own null pool and ranked by the same panel scores. Because targets of the same panel share one query, panels are also treated as the independent units: for each panel, the mean log rank of its targets is compared with the same statistic for the null replicates, and the seven panel-level *p*-values are combined with Fisher’s method. The mismatched control is evaluated with ten random contexts per panel and summarized by the median over contexts.

Recall@*k* is the fraction of held-out members ranked among the top *k* candidates; Recall@100 and Recall@500 correspond to limited review budgets. NDCG@100 additionally rewards early placement, and the area under the receiver operating characteristic curve (AUROC) summarizes ranking over the whole candidate list. Gene sets are weighted equally within each source after averaging splits. Paired differences use 1,000 bootstrap resamples and Wilcoxon signed-rank tests with Benjamini–Hochberg adjustment (Benjamini and Hochberg, 1995). Because gene sets overlap, we emphasize effect sizes and agreement across training runs over *p*-values. Backbone and head diagnostics, a gene-level annotation-depletion test and a tissue-specific retrieval test are described in the supplement.

### 3.7 Reference methods

To situate GeneFacet’s retrieval performance against established paradigms, we compare it with both widely used static gene embeddings learned from diverse biological modalities and classical, non-learned ontology similarity measures, all scored under the same retrieval protocol. The reference embeddings cover graph-, ontology-, co-expression-, sequence- and single-cell-derived representations. Node2Vec (128 dimensions; walks of length 20, five per node, *p* = *q* = 1) and Onto2Vec (128 dimensions; walks of length 12 over GO relations and annotations, window 5) were trained on the same graph. Gene2Vec is used as the published 200-dimensional vectors, ESM-2 as mean-pooled t6_8M protein embeddings, and Geneformer and scGPT as the static input-token embeddings of the pretrained models. The single-cell models can produce contextual gene outputs within their own workflows; the reusable embedding table is the form that can be scored by the same seed-centroid protocol as every other representation, so the comparison concerns exported gene vectors rather than the full models. Coverage is 15,364 of 16,922 genes for Gene2Vec, 16,916 for ESM-2, 16,149 for Geneformer and 16,883 for scGPT. Missing genes are zero-filled and therefore receive a score of zero. Restricting the panel and source-balanced benchmarks to the 14,672 genes covered by every reference keeps the main comparisons in place: the contextual pipeline stays above its backbone and the mismatched control, and scGPT remains the strongest external embedding (Suppl. Table S4). In annotation recovery, only external embeddings learned without GO annotations are used (scGPT, Geneformer, Gene2Vec and ESM-2). Resnik and Lin (Resnik, 1995; Lin, 1998) score gene-set retrieval by a candidate’s best-match-average GO similarity to each seed, averaged over the seeds, and annotation recovery by the best match between the target term and a candidate’s remaining biological-process annotations in the masked annotation file. They are evaluated on the panels, the source-balanced subset, annotation recovery and the retrospective validation.

## 4. Results

### 4.1 The attention head responds to GO context

Before evaluating the model using the retrieval benchmarks, we checked that each training stage learned what it was designed to learn: the backbone should reproduce the relations of its training graph, and the head should change gene representations according to the context it receives, bringing together the genes that belong to that context. Both conditions hold. The backbone reconstructs its training graph (mean observed-edge AUROC 0.9945 against uniform non-edges; Suppl. Table S5). Across three training runs, conditioning raised a context-separation AUROC from 0.6375 to 0.8401, and positive genes were more coherent under their own context than under a random one in 95% of comparisons (Suppl. Table S6). To find out which parts of the head’s training objective (Section 3.4) are needed for retrieval, we retrained the head without each of its three loss terms in turn. Removing the contrastive loss lowered five-seed panel Recall@100 to the level of the global backbone, whereas removing either auxiliary loss left retrieval essentially unchanged; the auxiliary terms mainly shape matched-context discrimination (Suppl. Table S7). Among composed contexts, those containing GO terms reorganized disease-gene geometry most strongly (Suppl. Table S8), in line with the GO-defined training contexts (Section 3.4).

### 4.2 Manual contexts steer rankings across biological facets

To illustrate how a user-supplied context modulates prioritization for the *same* seed genes, and what happens when an unrelated context is supplied, we conducted a qualitative case study on the primary checkpoint with five pleiotropic DNA-damage-response seeds, *S* = {*TP53, BRCA1, ATM, CHEK2, ABL1*}, which bridge DNA double-strand break repair and p53-mediated apoptosis. Holding *S* fixed, we ranked all 16,917 non-seed genes under four conditions: the static global backbone, a manually specified homologous-recombination / double-strand break (DSB) repair context *C*_1_ (five GO terms covering double-strand break repair, homologous recombination, DNA recombination, DNA repair and recombinational repair), a manually specified intrinsic-apoptosis context *C*_2_ (five GO terms covering intrinsic apoptotic signaling, p53-mediated intrinsic apoptosis, apoptotic mitochondrial changes, mitochondrial cytochrome *c* release and positive regulation of apoptosis), and an unrelated blood-coagulation context *C*^*′*^ (five GO terms covering blood coagulation, fibrinolysis, platelet activation, hemostasis and fibrin clot formation) in which none of the five seeds is annotated; exact term names and identifiers are listed in Table 1. To avoid overlap across facets, we tracked the ranks of non-seed genes annotated exclusively to the terms of *C*_1_ (*n* = 247), *C*_2_ (*n* = 267) or *C*^*′*^ (*n* = 101). Because these annotations remain in the training graph, this is a transductive illustration of ranking modulation rather than a held-out benchmark.

**Table 1:** Manual context modulation for the same five pleiotropic DNA-damage seeds (*TP53, BRCA1, ATM, CHEK2, ABL1* ; 16,917 candidates, primary checkpoint). Target pathway sets are disjoint non-seed gene sets annotated exclusively to the five GO terms of *C*_1_, *C*_2_ or *C*^*′*^. Lower median rank and higher Recall@500 indicate stronger prioritization; bold marks the best retrieval for each DNA-damage facet.

|  | DSB / HR repair (*n* = 247) |  | Intrinsic apoptosis (*n* = 267) |  | Blood coagulation (*n* = 101) |  |
| Query context | Med. rank | R@500 (hits) | Med. rank | R@500 (hits) | Med. rank | R@500 (hits) |
|---|---|---|---|---|---|---|
| Global backbone (none) | 1,934 | 0.194 (48) | 4,401 | 0.075 (20) | 12,086 | 0.010 (1) |
| *C*<sub>1</sub>: DSB / HR repair | **769** | **0.320 (79)** | 4,183 | 0.067 (18) | 8,004 | 0.010 (1) |
| *C*<sub>2</sub>: Intrinsic apoptosis | 4,426 | 0.109 (27) | **2,073** | **0.187 (50)** | 5,991 | 0.020 (2) |
| *C*′: Blood coagulation (unrelated) | 2,101 | 0.158 (39) | 2,975 | 0.142 (38) | 9,043 | 0.010 (1) |

*C*<sub>1</sub>: *double-strand break repair* (GO:0006302), *double-strand break repair via homologous recombination* (GO:0000724), *DNA recombination* (GO:0006310), *DNA repair* (GO:0006281), *recombinational repair* (GO:0000725). *C*<sub>2</sub>: *intrinsic apoptotic signaling pathway* (GO:0097193), *intrinsic apoptotic signaling pathway by p53 class mediator* (GO:0072332), *apoptotic mitochondrial changes* (GO:0008637), *release of cytochrome c from mitochondria* (GO:0001836), *positive regulation of apoptotic process* (GO:0043065). *C*′: *blood coagulation* (GO:0007596), *fibrinolysis* (GO:0042730), *platelet activation* (GO:0030168), *hemostasis* (GO:0007599), *blood coagulation, fibrin clot formation* (GO:0072378).

Table 1 shows a clear double dissociation driven purely by the manual context. Conditioning on *C*_1_ improved the median rank of DSB-repair genes 2.5-fold (from 1,934 to 769) and raised their Recall@500 from 0.194 (48/247) to 0.320 (79/247), while leaving intrinsic apoptosis essentially unchanged (median 4,183). Canonical repair factors rose sharply, including *MAD2L2* (rank 32 to 6), *KAT5* (217 to 8), *NBN* (2,200 to 360), *BRCA2* (763 to 408), *RAD51* (910 to 543), *MRE11* (4,583 to 975) and *RAD50* (5,312 to 972). Switching the manual context to *C*_2_ for the exact same seeds reversed the ranking (only 29 of the top 100 candidates were shared between *C*_1_ and *C*_2_, Jaccard 0.17): intrinsic-apoptosis median rank improved from 4,401 to 2,073 and Recall@500 more than doubled from 0.075 (20/267) to 0.187 (50/267), while DSB-repair genes were pushed down (median 4,426; *BRCA2* fell to 3,965 and *RAD51* to 5,087). Correspondingly, canonical apoptotic regulators surged under *C*_2_, including *MDM2* (385 to 21, versus 1,658 under *C*_1_), *CDKN1A* (988 to 30), *BCL2L11* (1,777 to 146), *CASP9* (2,363 to 462) and *BAX* (3,674 to 700).

Supplying the unrelated context *C*^*′*^ clarifies how GeneFacet behaves when the seeds are unrelated in the requested context. Because candidates are scored by cosine similarity to the *seed centroid* in **z**^(*C′*)^, the model did *not* blindly push coagulation genes to the top: the 101 coagulation candidates remained in the lower half of the ranking (median rank 9,043, worse than uniform chance of 8,459; canonical factors *F2, F7, F10* and *FGA* ranked between 9,631 and 11,412). Instead, the ranking lost facet specificity: DSB-repair retrieval fell below the unconditioned backbone (median 2,101 versus 1,934; Recall@500 0.158 versus 0.194) and apoptosis underperformed *C*_2_, mirroring the mismatched-context controls reported across the benchmarks below. These three queries are available as built-in presets in the interactive demonstration (Software availability).

### 4.3 Context consistently improves panel retrieval

Seed-derived context improved Genomics England panel retrieval over the model’s own backbone at every seed-set size and in all three independently trained checkpoints (Fig. 2; Suppl. Table S9). Across checkpoints, mean Recall@100 rose from 0.052±0.003 to 0.078±0.009 with five seeds, from 0.057±0.010 to 0.108±0.011 with ten and from 0.036±0.003 to 0.070±0.005 with twenty, and the mismatched control stayed below the contextual pipeline throughout. Absolute recall is lower with twenty seeds than with ten for a reason unrelated to the method: a panel can be evaluated with twenty seeds only if it has at least 22 genes in the graph (twenty seeds plus two held-out genes). Five small panels, which are among the easiest, do not reach that size, so the twenty-seed average is computed over 9 panels instead of 14, and these are harder on average. On the 9 panels evaluable at every size, recall increased steadily with the number of seeds (context 0.042, 0.059 and 0.070; backbone 0.027, 0.034 and 0.036), while the mismatched control stayed at the level of the backbone (0.027–0.029), so on these panels the whole gain comes from the query’s own context (Suppl. Table S10).

**Figure 2:**
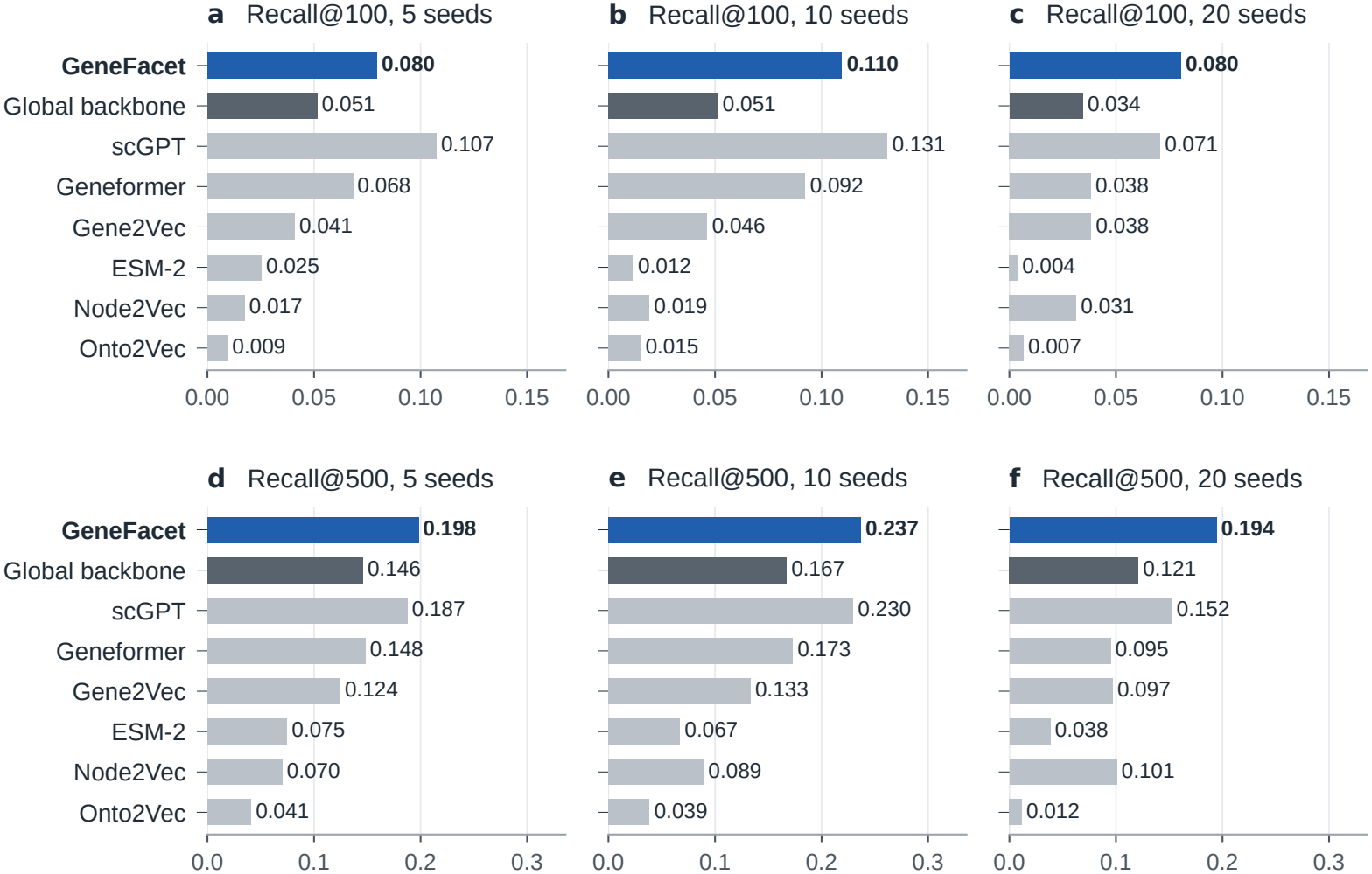
Genomics England panel retrieval with 5, 10 and 20 seed genes: (a–c) Recall@100 and (d–f) Recall@500 for GeneFacet (blue), its global backbone (dark grey) and six external gene representations (light grey). Values are means over ten random splits per panel for the primary checkpoint, over the 14 panels evaluable with 5 and 10 seeds and the nine evaluable with 20 seeds.

Among learned gene representations, GeneFacet ranked held-out panel genes highest on Recall@500 at every seed-set size and on Recall@100 with twenty seeds (Fig. 2). scGPT token embeddings, the strongest external model, reached a higher Recall@100 with five and ten seeds; this advantage came mainly from two small panels (epidermolysis bullosa and congenital adrenal hypoplasia), and on the panels evaluable at every size the two were close with five and ten seeds (0.036 versus 0.041, 0.051 versus 0.053) and the contextual pipeline led with twenty (0.080 versus 0.071). GO-semantic similarity, which reads the curated GO hierarchy directly, achieved the highest recall on these curated panels (Suppl. Table S3).

### 4.4 Context helps most where gene sets share curated functions

Across the 13,571-set benchmark, conditioning improved Recall@100 over the backbone in 6 of the 7 resources, and the improvement was positive in all three training runs for 6 resources of the source-balanced subset (Fig. 3; Suppl. Tables S11–S13). Among learned representations, GeneFacet achieved the highest Recall@100 for GenCC, HPO and Orphanet: GenCC 0.176 (scGPT 0.147), Orphanet 0.178 (0.130) and HPO 0.053 (0.050), the largest resource with 6,307 phenotype gene sets. The paired advantage over scGPT was significant for Orphanet and HPO (BH-adjusted *q* = 2.9 × 10^−4^ and 4.0 × 10^−11^) but not for GenCC (*q* = 0.083).

**Figure 3:**
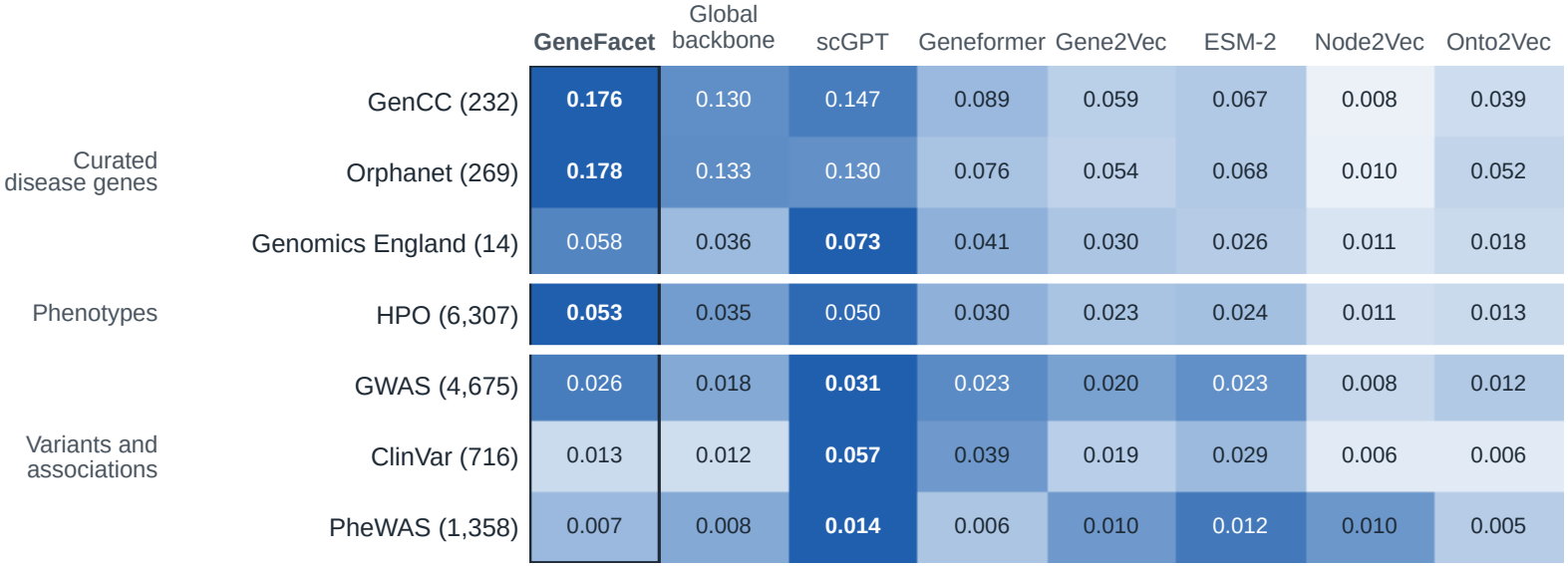
Recall@100 of each gene representation in the 13,571-set benchmark (primary checkpoint, nominal 10% seed fraction). Rows are resources with their number of gene sets; colour is scaled to the best representation in each row and bold marks the best value.

scGPT token embeddings were strongest for Genomics England panels at this seed fraction and for the variant- and association-derived resources (GWAS, ClinVar and PheWAS). For ClinVar, the reason lies in how its gene sets are formed: 610 of the 716 sets are copy-number variants, that is, contiguous genes of one genomic region rather than genes sharing a function. Expression-trained embeddings place genomic neighbours closer together (AUROC 0.62 for scGPT and 0.60 for Geneformer for separating gene pairs less than 1 Mb apart from random pairs, against 0.55 for the graph backbone), and on these region-defined sets they reach an AUROC of 0.64, against 0.52 for the contextual pipeline (Suppl. Table S14). The two families are therefore complementary: expression-trained embeddings capture positional and co-expression structure, and contextual conditioning captures shared curated function.

The head contributes in two ways. It maps genes into a space that is better suited to disease-gene retrieval, which the mismatched control already benefits from (for HPO, Recall@100 0.035 for the backbone, 0.050 with mismatched context and 0.053 with seed-derived context), and it adapts that space to the query. The query-specific part grows with the information the query provides. Because of the 10% seed fraction, 52% of the benchmark queries have only two seeds; with 21–50 seeds, 73% of the improvement over the backbone required the query’s own context (Suppl. Table S15), consistent with the panel results above.

On the source-balanced subset, where the GO-semantic references were also evaluated, Resnik and Lin achieved the highest Recall@100 in six of the seven resources (0.142 and 0.128, source-weighted; Suppl. Table S16), reflecting their direct use of curated GO structure and information content, while GeneFacet (0.070) was on par with the best external embedding (scGPT, 0.067) and above its backbone (0.052).

### 4.5 Conditioning on a GO term recovers annotations hidden during training

This experiment asks whether the model can find the genes that carry a GO function when that annotation is missing from the graph, as happens for genes whose function has not yet been curated. We removed 20% of the eligible gene–GO annotations and retrained both stages on the reduced graph. For each affected GO term, its remaining annotated genes were used as seeds and the term itself as the only context token, and the genes whose annotation had been removed had to be ranked at the top. Conditioning on the target term raised Recall@100 over the global backbone from 0.134 to 0.183 and AUROC from 0.824 to 0.877 across three independently masked graphs (Fig. 4; Suppl. Table S17). The backbone is the information-matched comparison, with both seeing the same retained annotations, ontology and expression, and the gain comes from using the target term as context. GO-semantic similarity, computed from the same masked annotation file, placed more hidden genes in the top 100 (Recall@100 0.218 for Resnik and 0.213 for Lin), whereas the contextual pipeline ranked the whole candidate list better (AUROC 0.877 against 0.801 and 0.804). External embeddings learned without GO annotations recovered fewer hidden genes (AUROC 0.652–0.708 and Recall@100 0.064–0.089 for scGPT, Geneformer, Gene2Vec and ESM-2).

**Figure 4:**
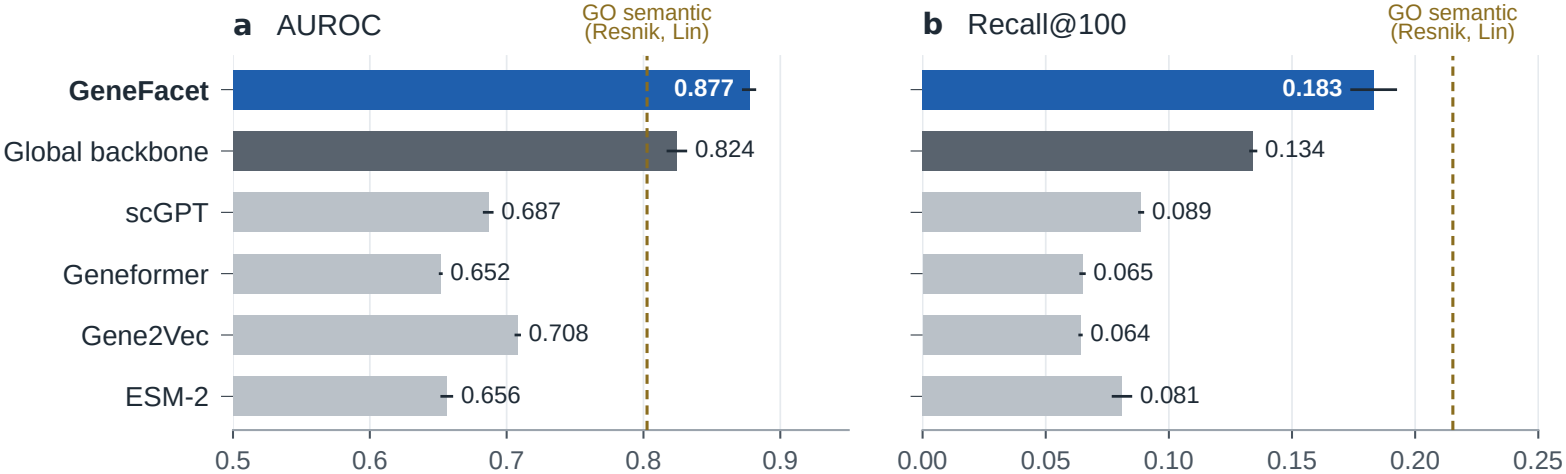
Recovery of GO annotations removed before retraining, across three independently masked graphs: (a) AUROC and (b) Recall@100. Bars show means and whiskers show sample standard deviations; external representations were learned without GO annotations. The dashed line marks GO-semantic similarity (mean of Resnik and Lin; AUROC 0.80, Recall@100 0.216).

### 4.6 Context retrieves genes curated after the graph was built

This test asks whether context helps to find genes whose association with a panel was established only after the graph was built, and which therefore could not have influenced training. Seven of the 16 panels added eligible genes after 4 November 2024, giving 19 targets in the graph: 12 promotions and 7 discoveries (Suppl. Tables S18 and S19). GeneFacet placed 4 of them in the top 500 of about 16,900 candidates, against 1.39 expected for genes of similar annotation depth (permutation *p* = 0.034; Table 2), and against 1 for its global backbone and 1.5 on average for the mismatched control. Treating the panels rather than the targets as independent units gave *p* = 0.010. Context therefore carries over to genes whose curation postdates the graph. GeneFacet was not the strongest scorer overall: Resnik similarity placed more targets in the top 500 (5 of 19), mainly promotions, as discussed below.

**Table 2:** Retrospective validation on Genomics England PanelApp: retrieval of 19 genes curated after the graph snapshot (12 promotions, 7 discoveries) from the green genes of each panel at the snapshot date.

| Scorer | Top-100 | Top-500 | Null top-500 | *p*<sub>500</sub> | Prom. top-500 | Disc. top-500 | Prom. % | Disc. % | Panel *p* |
|---|---|---|---|---|---|---|---|---|---|
| **GeneFacet (IC-ORA+cell type)** | **1/19** | **4/19** | **1.39** | **0.034** | **3/12** | **1/7** | **19.5** | **18.9** | **0.010** |
| GeneFacet (GO only; standard selection) | 0/19 | 4/19 | 1.53 | 0.052 | 3/12 | 1/7 | 20.0 | 21.5 | 0.030 |
| GeneFacet (mismatched context) | 0.5/19 | 1.5/19 | 1.46 | 0.779 | 1.4/12 | 0.1/7 | 15.1 | 38.2 | 0.141 |
| Global backbone | 0/19 | 1/19 | 0.97 | 0.638 | 1/12 | 0/7 | 26.6 | 44.2 | 0.254 |
| scGPT token embedding | 1/19 | 2/19 | 0.54 | 0.098 | 1/12 | 1/7 | 23.7 | 47.7 | 1.75e-04 |
| Geneformer token embedding | 1/19 | 3/19 | 0.40 | 0.006 | 2/12 | 1/7 | 28.8 | 32.6 | 1.24e-04 |
| Gene2Vec | 1/19 | 1/19 | 0.73 | 0.529 | 1/12 | 0/7 | 35.8 | 41.3 | 0.069 |
| ESM-2 | 1/19 | 1/19 | 0.63 | 0.471 | 1/12 | 0/7 | 35.4 | 66.5 | 0.097 |
| Node2Vec | 1/19 | 3/19 | 1.57 | 0.195 | 3/12 | 0/7 | 16.9 | 21.0 | 0.055 |
| Onto2Vec | 0/19 | 0/19 | 0.26 | 1.000 | 0/12 | 0/7 | 72.4 | 85.9 | 0.281 |
| Resnik (GO reference) | 3/19 | 5/19 | 2.05 | 0.031 | 4/12 | 1/7 | 7.0 | 27.3 | 4.56e-04 |
| Lin (GO reference) | 1/19 | 3/19 | 2.08 | 0.349 | 3/12 | 0/7 | 9.4 | 24.4 | 0.013 |

Bold: GeneFacet; underlined: best value in each column (ties in Disc. top-500 not marked). Counts are targets ranked within the top *k* of about 16,900 candidates (mid-ranks for ties). Null top-500: expected count when each target is replaced by a random gene of similar GO annotation depth, ranked by the same scores; *p*<sub>500</sub>: permutation *p*-value of the observed top-500 count against 10,000 such replicates. Prom./Disc.: promotions and discoveries. %: median rank percentile of the targets (lower is better). Panel *p*: Fisher combination of the panel-level permutation *p*-values, treating the 7 panels with targets as independent units. Uniform ranking would expect 0.56 targets in the top 500. Mismatched context: counts and percentiles are means and the permutation statistics medians over ten random contexts per panel.

The pipeline performed as well for genes new to a panel as for genes promoted from review status: the median rank percentile was 18.9 for discoveries, the lowest among the scorers in Table 2, and 19.5 for promotions. Among the discoveries, *ALPL* (amelogenesis imperfecta) reached the top 500. GO-semantic similarity was strongest for promotions, whose annotations often already resembled those of the seeds (median percentile 7.0 for Resnik, which placed 5 targets in the top 500), and weaker for discoveries (27.3). Geneformer and scGPT also ranked the targets above comparable genes at the panel level (Table 2), with fewer of them in the top 500.

## 5. Discussion

GeneFacet turns a reusable gene embedding into a query-dependent one. In every evaluation, conditioning on an explicit or seed-derived context improved retrieval over the model’s own backbone, and our DNA-damage case study (Section 4.2) shows how manually changing the context steers candidate rankings across distinct biological facets of the same seed genes while losing facet specificity under an unrelated context. Among learned gene representations, GeneFacet was the most accurate where gene sets share curated functions: in Orphanet, GenCC and HPO gene sets, in panel Recall@500 and in the recovery of hidden GO annotations. Because one backbone and one head serve every query, a user can move from one biological question to the next without retraining, and the precomputed, fixed backbone embeddings avoid repeating graph message passing.

The head contributes a transformation that suits disease-gene retrieval in general and an adaptation to the specific query. The second component is what distinguishes a conditional representation, and it became the larger one when the query provided enough seeds: on panels evaluable with 5 to 20 seeds the mismatched control stayed at the level of the backbone, and in the multi-source benchmark the query-specific share rose from a minority with two seeds to 73% with 21–50 seeds. Richer queries therefore benefit most from conditioning.

The comparisons also show how different representations complement one another. Expression-trained single-cell embeddings were strongest for variant- and association-derived gene sets, many of which are defined by genomic position rather than function, and for tissue-specific retrieval, whereas contextual conditioning excelled where enrichment analysis can capture a shared function. GO-semantic similarity remains a strong reference whenever the target set is defined through curated GO annotation, because it reads the ontology and its information content directly. The learned space offers what such a measure does not: a single vector space that accepts tissue and cell-type context, ranks whole candidate lists well (annotation-recovery AUROC 0.877 against 0.80) and gave its best ranks for genes newly added to panels, consistent with drawing on graph-neighbourhood and expression evidence beyond direct annotation overlap.

The same interface accepts tissue and cell-type tokens, which opens the way to expression-defined queries. In tissue-specific gene sets, conditioning raised Recall@100 above the global backbone at every seed-set size (Suppl. Table S20). The graph currently limits what tissue tokens can contribute: because a gene is linked to every tissue in which it is detected, almost every gene is linked to almost every tissue, and the backbone assigns the 45 tissues nearly identical embeddings (mean pairwise cosine 0.991, against 0.23 for their text features), whereas cell types and GO terms remain distinct (0.18 and 0.17; Suppl. Table S21). Keeping only tissue-enriched expression edges would give each tissue token its own identity and is the most direct way to strengthen these queries.

Nothing in the two-stage design is specific to genes. Any heterogeneous knowledge graph in which entities of one type are ranked for a query expressed through entities of other types fits the same pattern: a backbone encodes the graph once, and a shared cross-attention head re-embeds the ranked entities given the query nodes. Context-aware recommendation, where items are ranked given user, session or situational nodes, and relation-conditioned knowledge-graph completion are natural candidates. The biological case study shows that such a head can be trained from graph relations alone and reused across thousands of queries.

## 6. Limitations and outlook

Several methodological limitations should be kept in mind when interpreting these results. First, all retrieval benchmarks are transductive: candidate genes and their graph relations remain present during training, so the experiments measure recovery of known disease-set members rather than discovery of uncharacterized genes. Similarly, the retrospective PanelApp validation is retrospective with respect to clinical curation rather than to biological literature, and its 19 eligible targets come from seven panels. Even in the masked annotation-recovery benchmark, removing the evaluated gene–GO edges leaves related ontology paths, neighbouring annotations and expression edges intact, and clinical resources such as HPO, Orphanet and GenCC partially draw on the same underlying literature as GO. Consistent with this reliance on existing functional knowledge, conditioning did not improve top-100 retrieval among genes whose GO annotations had been largely stripped (mean Recall@100 over HPO and panel sets 0.064 versus 0.074 with five seeds; Suppl. Table S22), showing that contextual prioritization currently depends on candidates possessing at least partial functional annotation.

Second, cross-method comparisons inevitably reflect differences in the information accessible to each family of models. The contextual pipeline leverages query-specific ontology and expression tokens, whereas static reference embeddings receive only a seed centroid, Resnik and Lin read the curated GO hierarchy directly, and single-cell foundation models are evaluated through their exported token-embedding tables rather than their full native contextual inference workflows. In addition, because disease and phenotype gene sets overlap substantially across and within public resources, paired significance tests and bootstrap intervals over gene sets are necessarily approximate, which is why we emphasize effect sizes and consistency across training replicates.

Third, the automatic seed-only query builder (*IC-ORA+cell type*) was designed without a separate held-out hyperparameter selection benchmark, although our one-at-a-time sensitivity analysis showed that retrieval gains remained stable across all 14 tested configurations (Suppl. Table S2). More fundamentally, whenever contexts are constructed automatically from seed genes alone, queries inherit the statistical biases of over-representation analysis: very small seed sets rarely reach statistical significance (consistent with the small query-specific share observed for two-seed queries in Suppl. Table S15), large or heterogeneous sets can be dominated by a subset of seeds that skews the enriched terms toward one sub-pathway, and enrichment depends heavily on how thoroughly the seed genes are annotated in GO (echoing the annotation-depletion stress test in Suppl. Table S22). Supplying or refining contexts manually mitigates these biases whenever domain expertise is available.

Finally, graph coverage imposes practical boundaries on current deployment. Because the gnomAD v4.1 constraint table used for gene features covers autosomes only and sources were joined by gene symbol, X- and Y-linked genes as well as renamed symbols are absent from the graph, removing 1–6% of benchmark set members (Suppl. Table S1). Addressing these limitations points to four direct next steps: rebuilding the graph with identifier-based joins to restore sex-chromosome and renamed genes, sparsifying tissue expression to tissue-enriched edges so tissue tokens acquire distinct representations, exploring phase-2 objectives that optimize seed-to-held-out retrieval directly, and expanding retrospective validation across additional diagnostic panels and clinical curation resources.

## 7. Conclusion

Reusable gene embeddings usually force a trade-off: either compress every biological role of a gene into one static vector, or retrain a separate model for each task. *GeneFacet* avoids both extremes by making biological context an explicit query-time input over a frozen heterogeneous graph. Across disease panels, multi-resource gene-set benchmarks, masked annotation recovery, and newly curated genes, conditioning on explicit or seed-derived context consistently improved retrieval over the same static backbone without per-query retraining. Beyond these gains, our benchmarks clarify how different gene representations complement one another in practice. Contextualized graph embeddings are strongest when prioritization relies on functional and clinical annotations, expression-trained single-cell models add value on variant- and association-derived sets, and direct GO-semantic similarity remains a solid reference for GO-defined queries.

A direct comparison with other context-specific gene representations, such as PINNACLE or CONE, was not possible, and this reflects a gap in the field rather than a limitation of any single method. Each of those systems fixes its list of contexts before training (for example, the cell types of a single-cell atlas or specific interactome conditions) and produces one static representation per gene for each listed context. Because they cannot compose a query-specific context at inference time from arbitrary GO terms, tissues and cell types (or derive one automatically from seed genes), using them on diverse disease gene sets would require manually assigning each query to a single predefined context that often does not exist. They are also trained on different inputs and gene universes, so differences in retrieval would mix the effect of conditioning with that of the underlying data. As a result, each context-aware gene representation is currently evaluated on its own tasks, and they cannot be ranked against one another. A shared benchmark, with a common gene universe, queries specified as seed genes plus optional context nodes, and a single retrieval protocol and set of metrics, would make such comparisons meaningful; the protocol used here, which scores every representation through the same seed-centroid ranking, is one possible starting point.

Because the cross-attention head already accepts arbitrary user-defined combinations of GO, tissue and cell-type nodes, GeneFacet supports both hypothesis-driven manual contexts and automated seed-only prioritization within one framework. Pairing this frozen-backbone design with graphs that separate tissues and cell types more sharply is a direct next step toward extending query-time adaptation to expression-driven prioritization.

## Software availability

The model and the code for all the experiments is available on Github: https://github.com/Mellandd/genefacet.

The *Contextual Gene Space* demonstration is hosted at https://huggingface.co/spaces/Melland/contextual-gene-space. Its interface supports manual or seed-derived selection of GO, tissue and cell-type contexts (including built-in presets for the case study in Section 4.2), side-by-side global and contextual principal component analysis (PCA) projections, inspection of prioritized candidate rankings and rank shifts, and direct export of the generated 256-dimensional contextual gene embeddings in NumPy (.npz), PyTorch (.pt), .tsv.gz and .csv formats.

