## Supplementary material for "GeneFacet: Contextual gene representations in heterogeneous biological graphs"



### Abstract

This supplement reports the diagnostics, complete result tables and protocol details behind the main text. Tables are numbered in the order in which they are cited in the main text. The supplement covers the gene universe and query-builder settings, the comparison of all scorers on panels, backbone and context-response diagnostics, panel retrieval across checkpoints, the multi-source benchmark, annotation recovery, the PanelApp retrospective validation, and tissue tokens and stress tests.


### 1. Gene universe and query construction

*Gene universe.* Table S1 counts the benchmark member genes outside the graph. Genes on chrX and chrY are absent because the gnomAD v4.1 constraint table used for the gene features covers autosomes only; autosomal genes are absent when a source of the gene universe lacks them or a symbol did not join.

*Query-builder settings.* Each of the five IC-ORA+cell type settings was varied one at a time on the panels and the source-balanced subset, with the splits of the main analyses (Table S2). Every variant stays above the global backbone, and none of the default values is uniquely best.


[*] Corresponding author
[1] Those authors contributed equally

Table S1: Benchmark member genes outside the graph's gene universe.

| Source | Member genes | In graph | chrX/Y | chrX/Y share | Autosomal, absent | Symbol not in Ensembl | Sets losing a chrX/Y gene |
|---|---:|---:|---:|---:|---:|---:|---:|
| ClinVar | 2,149 | 1,825 | 19 | 0.9% | 145 | 152 | 3/716 |
| GenCC | 2,327 | 2,184 | 80 | 3.4% | 27 | 4 | 55/232 |
| GWAS | 22,246 | 13,027 | 314 | 1.4% | 8905 | 0 | 217/4,675 |
| HPO | 5,250 | 4,819 | 285 | 5.4% | 103 | 13 | 5,390/11,794 |
| Orphanet | 2,155 | 2,020 | 76 | 3.5% | 36 | 13 | 56/269 |
| Genomics England panels | 419 | 385 | 26 | 6.2% | 3 | 5 | 10/14 |
| PheWAS | 1,775 | 1,536 | 17 | 1.0% | 64 | 158 | 815/1,358 |

Distinct member genes per source, classified by GRCh38 location (Ensembl 115). Counts cover the gene sets in the evaluated catalog, except HPO, which is classified over all HPO terms in the annotation file. Autosomal genes are absent from at least one source of the gene universe.

### 2. Scorer comparison on panels and reference coverage

*All scorers.* Table S3 compares all scorers on the primary checkpoint at 5, 10 and 20 seeds, including contextual variants, external embeddings, Resnik, Lin and random ranking.

Table S3: Fixed-seed Genomics England panel retrieval for every evaluated scorer and seed size.

| Seeds | Scorer | R@100 | R@500 | NDCG@100 | AUROC |
|---:|---|---:|---:|---:|---:|
| 5 | ESM-2 | 0.025 | 0.075 | 0.017 | 0.588 |
| 5 | Gene2Vec | 0.041 | 0.124 | 0.024 | 0.662 |
| 5 | Geneformer token embedding | 0.068 | 0.148 | 0.054 | 0.635 |
| 5 | GeneFacet (GO+tissue; standard selection) | 0.057 | 0.170 | 0.032 | 0.726 |
| 5 | GeneFacet (cell type only) | 0.072 | 0.192 | 0.043 | 0.728 |
| 5 | GeneFacet (GO+tissue; refined selection) | 0.059 | 0.169 | 0.033 | 0.727 |
| 5 | GeneFacet (IC-ORA+cell type) | 0.080 | 0.198 | 0.041 | 0.734 |
| 5 | GeneFacet (GO only; IC-weighted) | 0.076 | 0.197 | 0.041 | 0.732 |
| 5 | GeneFacet (tissue only; refined selection) | 0.073 | 0.194 | 0.048 | 0.728 |
| 5 | GeneFacet (GO+tissue+cell type) | 0.071 | 0.184 | 0.038 | 0.731 |
| 5 | GeneFacet (GO only; standard selection) | 0.073 | 0.196 | 0.039 | 0.729 |
| 5 | GeneFacet (tissue only; standard selection) | 0.065 | 0.180 | 0.042 | 0.724 |
| 5 | GeneFacet (tissue+cell type) | 0.072 | 0.198 | 0.044 | 0.731 |
| 5 | GeneFacet (mismatched context) | 0.063 | 0.166 | 0.037 | 0.706 |
| 5 | Global backbone | 0.051 | 0.146 | 0.031 | 0.690 |

Table S3 – continued

| Seeds | Scorer | R@100 | R@500 | NDCG@100 | AUROC |
|---:|:---|---:|---:|---:|---:|
| 5 | Lin (GO reference) | 0.172 | 0.326 | 0.133 | 0.807 |
| 5 | Node2Vec | 0.017 | 0.070 | 0.011 | 0.583 |
| 5 | Onto2Vec | 0.009 | 0.041 | 0.004 | 0.453 |
| 5 | Random | 0.006 | 0.027 | 0.004 | 0.503 |
| 5 | Resnik (GO reference) | 0.210 | 0.353 | 0.162 | 0.823 |
| 5 | scGPT token embedding | 0.107 | 0.187 | 0.088 | 0.652 |
| 10 | ESM-2 | 0.012 | 0.067 | 0.008 | 0.583 |
| 10 | Gene2Vec | 0.046 | 0.133 | 0.022 | 0.687 |
| 10 | Geneformer token embedding | 0.092 | 0.173 | 0.065 | 0.651 |
| 10 | GeneFacet (GO+tissue; standard selection) | 0.080 | 0.215 | 0.036 | 0.751 |
| 10 | GeneFacet (cell type only) | 0.077 | 0.196 | 0.040 | 0.722 |
| 10 | GeneFacet (GO+tissue; refined selection) | 0.074 | 0.216 | 0.034 | 0.752 |
| 10 | GeneFacet (IC-ORA+cell type) | 0.110 | 0.237 | 0.051 | 0.754 |
| 10 | GeneFacet (GO only; IC-weighted) | 0.089 | 0.240 | 0.047 | 0.753 |
| 10 | GeneFacet (tissue only; refined selection) | 0.084 | 0.209 | 0.049 | 0.734 |
| 10 | GeneFacet (GO+tissue+cell type) | 0.074 | 0.228 | 0.036 | 0.751 |
| 10 | GeneFacet (GO only; standard selection) | 0.086 | 0.236 | 0.045 | 0.752 |
| 10 | GeneFacet (tissue only; standard selection) | 0.078 | 0.218 | 0.049 | 0.736 |
| 10 | GeneFacet (tissue+cell type) | 0.075 | 0.204 | 0.042 | 0.724 |
| 10 | GeneFacet (mismatched context) | 0.063 | 0.162 | 0.041 | 0.703 |
| 10 | Global backbone | 0.051 | 0.167 | 0.025 | 0.698 |
| 10 | Lin (GO reference) | 0.191 | 0.363 | 0.149 | 0.824 |
| 10 | Node2Vec | 0.019 | 0.089 | 0.011 | 0.611 |
| 10 | Onto2Vec | 0.015 | 0.039 | 0.005 | 0.455 |
| 10 | Random | 0.007 | 0.026 | 0.004 | 0.496 |
| 10 | Resnik (GO reference) | 0.235 | 0.404 | 0.189 | 0.842 |
| 10 | scGPT token embedding | 0.131 | 0.230 | 0.090 | 0.672 |
| 20 | ESM-2 | 0.004 | 0.038 | 0.002 | 0.542 |
| 20 | Gene2Vec | 0.038 | 0.097 | 0.018 | 0.658 |
| 20 | Geneformer token embedding | 0.038 | 0.095 | 0.021 | 0.611 |
| 20 | GeneFacet (GO+tissue; standard selection) | 0.076 | 0.196 | 0.032 | 0.770 |
| 20 | GeneFacet (cell type only) | 0.043 | 0.158 | 0.026 | 0.710 |

Table S3 – continued

| Seeds | Scorer | R@100 | R@500 | NDCG@100 | AUROC |
|---:|:---|---:|---:|---:|---:|
| 20 | GeneFacet (GO+tissue; refined selection) | 0.059 | 0.194 | 0.026 | 0.771 |
| 20 | GeneFacet (IC-ORA+cell type) | 0.080 | 0.194 | 0.032 | 0.771 |
| 20 | GeneFacet (GO only; IC-weighted) | 0.070 | 0.200 | 0.030 | 0.770 |
| 20 | GeneFacet (tissue only; refined selection) | 0.056 | 0.162 | 0.027 | 0.709 |
| 20 | GeneFacet (GO+tissue+cell type) | 0.058 | 0.211 | 0.025 | 0.770 |
| 20 | GeneFacet (GO only; standard selection) | 0.071 | 0.199 | 0.031 | 0.770 |
| 20 | GeneFacet (tissue only; standard selection) | 0.068 | 0.185 | 0.041 | 0.737 |
| 20 | GeneFacet (tissue+cell type) | 0.048 | 0.157 | 0.028 | 0.711 |
| 20 | GeneFacet (mismatched context) | 0.024 | 0.111 | 0.019 | 0.693 |
| 20 | Global backbone | 0.034 | 0.121 | 0.019 | 0.693 |
| 20 | Lin (GO reference) | 0.137 | 0.275 | 0.096 | 0.816 |
| 20 | Node2Vec | 0.031 | 0.101 | 0.018 | 0.618 |
| 20 | Onto2Vec | 0.007 | 0.012 | 0.004 | 0.409 |
| 20 | Random | 0.003 | 0.025 | 0.002 | 0.475 |
| 20 | Resnik (GO reference) | 0.186 | 0.331 | 0.135 | 0.839 |
| 20 | scGPT token embedding | 0.071 | 0.152 | 0.044 | 0.679 |

*Reference coverage.* Table S4 repeats the panel and source-balanced comparisons on the genes covered by every external embedding, so that no scorer handles zero-filled vectors.

### 3. Backbone and context-response diagnostics

*Backbone.* Table S5 reports how well the global encoder preserves its training graph. Observed-edge discrimination compares observed edges with uniformly sampled non-edges after encoding the complete graph, so it is a reconstruction diagnostic rather than held-out link prediction. Expression-ranking correlation is higher for cell types than for tissues, and neighbourhood recovery ranges from gene–GO annotations to Cell Ontology relations.

*Context response.* One hundred deterministic contexts were sampled with the phase-2 rules. Context separation splits the positive genes of each context into an anchor half, which defines the centroid, and an evaluation half

Table S2: Sensitivity of retrieval (Recall@100) to the query-builder settings, varied one at a time.

| IC-ORA+cell type setting | Panels, 5 seeds | Panels, 10 seeds | Panels, 20 seeds | Balanced subset |
| --- | --- | --- | --- | --- |
| Default (15, 0.05, 2,000, 1.2, 5) | 0.080 | 0.110 | 0.080 | 0.070 |
| Cell-type enrichment = 1.1 | 0.080 | 0.110 | 0.080 | 0.070 |
| Cell-type enrichment = 1.5 | 0.080 | 0.110 | 0.080 | 0.070 |
| $q$ threshold = 0.01 | 0.081 | 0.109 | 0.083 | 0.070 |
| $q$ threshold = 0.1 | 0.072 | 0.108 | 0.080 | 0.070 |
| Max. term size = 1000 | 0.082 | 0.109 | 0.081 | 0.071 |
| Max. term size = none | 0.077 | 0.106 | 0.080 | 0.069 |
| Max. term size = 500 | 0.090 | 0.111 | 0.081 | 0.072 |
| Max. term size = 5000 | 0.077 | 0.106 | 0.080 | 0.069 |
| GO terms = 10 | 0.083 | 0.091 | 0.085 | 0.070 |
| GO terms = 25 | 0.074 | 0.102 | 0.050 | 0.070 |
| GO terms = 5 | 0.085 | 0.099 | 0.080 | 0.070 |
| Cell types = 0 | 0.076 | 0.089 | 0.070 | 0.074 |
| Cell types = 10 | 0.083 | 0.112 | 0.067 | 0.071 |
| Cell types = 3 | 0.078 | 0.100 | 0.074 | 0.069 |
| Global backbone (reference) | 0.051 | 0.051 | 0.034 | 0.052 |

Same splits as the main analyses (primary checkpoint). Panels: 14 Genomics England panels (nine with 20 seeds); balanced subset: 314 sets, source-weighted mean.

scored alongside negative genes. Matched-context discrimination asks whether positive genes are more coherent under their own context than under an independently sampled one. Both diagnostics follow the training distribution and test learned behaviour rather than disease prediction (Table S6).

*Loss ablations.* Each phase-2 loss was removed separately for each training seed, reusing that seed's frozen backbone (Table S7). Removing the contextual contrastive loss lowers both context separation and panel retrieval to roughly the level of the global backbone. Removing the mismatch term mainly reduces matched-context discrimination, and removing the similarity term has small effects; neither auxiliary loss is needed for retrieval.

*Context composition.* All seven non-empty combinations of tissue, GO and cell-type context were evaluated on 15 Genomics England panels and 60 HPO phenotypes, building the context from the complete gene set. A deterministic highest-enrichment tissue was used when no tissue reached 1.5-fold enrichment, and cell-type-only context was available for 55 of the 60 phenotypes. Silhouette changes therefore describe representation geometry rather than retrieval (Table S8). GO-containing contexts give the largest changes. Mismatched context also increases silhouette, so part of the change comes from the learned

Table S4: Recall@100 restricted to the genes covered by every external embedding (no zero-filled vectors for any scorer).

| Scorer | Panels, 5 seeds | Panels, 10 seeds | Panels, 20 seeds | Balanced subset |
|---|---:|---:|---:|---:|
| GeneFacet (IC-ORA+cell type) | 0.101 | 0.101 | 0.065 | 0.077 |
| GeneFacet (mismatched context) | 0.073 | 0.051 | 0.022 | 0.074 |
| Global backbone | 0.069 | 0.041 | 0.037 | 0.059 |
| scGPT token embedding | 0.128 | 0.149 | 0.063 | 0.079 |
| Geneformer token embedding | 0.082 | 0.107 | 0.033 | 0.050 |
| Gene2Vec | 0.046 | 0.040 | 0.046 | 0.038 |
| ESM-2 | 0.025 | 0.010 | 0.003 | 0.038 |

Gene sets keep only covered genes and uncovered candidates are ranked last for every scorer; splits therefore differ from the main analyses.

Table S5: Training-graph diagnostics. For observed-edge discrimination the final columns are AUROC and average precision; for expression they are mean Spearman correlation and hit@10; for neighbourhood preservation they are hit@10 and hit@50.

| Relation | Protocol | AUROC / Spearman / Hit@10 | AP / Hit@10 / Hit@50 |
|---|---:|---:|---:|
| gene-related_to-term | Observed-edge discrimination | 0.9892 | 0.9898 |
| term-go_rel-term | Observed-edge discrimination | 0.9975 | 0.9973 |
| cell_type-cl_rel-cell_type | Observed-edge discrimination | 0.9968 | 0.9910 |
| Gene–tissue expression | Ranking | 0.1990 | 0.2683 |
| Gene–cell-type expression | Ranking | 0.6618 | 0.1379 |
| term-go_rel-term | Neighbourhood | 0.6244 | 0.8522 |
| cell_type-cl_rel-cell_type | Neighbourhood | 0.8446 | 0.9916 |
| gene-related_to-term | Neighbourhood | 0.4531 | 0.5201 |

Embeddings were computed from the complete graph before evaluation, so observed-edge discrimination is not held-out link prediction. Uniformly sampled non-edges make AUROC optimistic. Expression edges are evaluated as rankings because their subgraphs are dense.

transformation itself.

### 4. Panel retrieval across checkpoints and seed-set sizes

*Training replications.* Table S9 reports the three training replications shown in Fig. 2 of the main text; its means need not equal the primary-checkpoint values of Table S3.

*Panels evaluable at every seed-set size.* Five small panels cannot provide 20 seeds and two held-out genes, and these are among the panels on which every scorer does best. Table S10 therefore also reports the 9 panels evaluable at every size, on which all representations improve with more seeds.

Table S6: Context sensitivity and mismatch discrimination across three independently trained checkpoints. Values are mean ± SD; each checkpoint was evaluated on the same 100 deterministic contexts.

| Representation/test | AUROC | AP | Accuracy/margin |
|---|---|---|---|
| Global | 0.6375 ± 0.0006 | 0.3523 ± 0.0040 | – |
| Contextual | 0.8401 ± 0.0014 | 0.5796 ± 0.0026 | – |
| Correct vs. wrong context | – | – | 0.950 ± 0.010 |
| Mean correct-context margin | – | – | 0.0804 ± 0.0025 |

Table S7: Phase-2 loss ablations across three independently trained contextual heads.

| Objective | L2 AUROC | Matched accuracy | R@100 (5) | R@100 (10) | R@100 (20) |
|---|---|---|---|---|---|
| Full objective | 0.840 ± 0.001 | 0.950 ± 0.010 | 0.078 ± 0.009 | 0.108 ± 0.011 | 0.070 ± 0.005 |
| Without $\mathcal{L}_{\text{context}}$ | 0.670 ± 0.018 | 0.803 ± 0.220 | 0.051 ± 0.007 | 0.051 ± 0.003 | 0.038 ± 0.006 |
| Without $\mathcal{L}_{\text{mismatch}}$ | 0.835 ± 0.004 | 0.907 ± 0.015 | 0.082 ± 0.004 | 0.111 ± 0.006 | 0.083 ± 0.004 |
| Without $\mathcal{L}_{\text{similarity}}$ | 0.835 ± 0.005 | 0.943 ± 0.012 | 0.077 ± 0.003 | 0.104 ± 0.010 | 0.076 ± 0.005 |

Values are mean ± SD across checkpoints. Retrieval columns use Genomics England panels; parentheses give the seed-set size.

### 5. Multi-source benchmark

The catalog contains 13,571 gene sets: 6,307 HPO, 4,675 GWAS, 1,358 PheWAS, 716 ClinVar, 269 Orphanet, 232 GenCC and 14 Genomics England panel sets. At the nominal 10% seed fraction, every set has all 12 scorers and finite headline metrics. Table S11 reports source-level means for all scorers, and Table S12 the paired comparisons, where positive deltas favour IC-ORA+cell type. Intervals are paired bootstrap intervals over gene sets after averaging splits, and Wilcoxon tests are adjusted within metric families. Gene sets overlap, so these statistics are approximate. Larger seed fractions were run only for some sources and are not used.

Table S11: Gene-set retrieval means for all 12 scorers by source at the 10% seed fraction.

| Source | Scorer | $n$ | R@100 | R@500 | NDCG@100 | AUROC |
|---|---|---|---|---|---|---|
| ClinVar | ESM-2 | 716 | 0.029 | 0.081 | 0.015 | 0.597 |
| ClinVar | Gene2Vec | 716 | 0.019 | 0.071 | 0.007 | 0.603 |
| ClinVar | Geneformer token embedding | 716 | 0.039 | 0.123 | 0.020 | 0.645 |

Table S11 – continued

| Source | Scorer | $n$ | R@100 | R@500 | NDCG@100 | AUROC |
|---|---|---:|---:|---:|---:|---:|
| ClinVar | GeneFacet (IC-ORA+cell type) | 716 | 0.013 | 0.046 | 0.006 | 0.525 |
| ClinVar | GeneFacet (GO+tissue+cell type) | 716 | 0.013 | 0.045 | 0.006 | 0.528 |
| ClinVar | GeneFacet (GO only; standard selection) | 471 | 0.014 | 0.040 | 0.008 | 0.505 |
| ClinVar | GeneFacet (mismatched context) | 716 | 0.014 | 0.047 | 0.006 | 0.539 |
| ClinVar | Global backbone | 716 | 0.012 | 0.046 | 0.005 | 0.515 |
| ClinVar | Node2Vec | 716 | 0.006 | 0.026 | 0.002 | 0.489 |
| ClinVar | Onto2Vec | 716 | 0.006 | 0.032 | 0.002 | 0.476 |
| ClinVar | Random | 716 | 0.006 | 0.030 | 0.002 | 0.502 |
| ClinVar | scGPT token embedding | 716 | 0.057 | 0.130 | 0.039 | 0.644 |
| GenCC | ESM-2 | 232 | 0.067 | 0.144 | 0.035 | 0.639 |
| GenCC | Gene2Vec | 232 | 0.059 | 0.148 | 0.025 | 0.682 |
| GenCC | Geneformer token embedding | 232 | 0.089 | 0.198 | 0.045 | 0.693 |
| GenCC | GeneFacet (IC-ORA+cell type) | 232 | 0.176 | 0.337 | 0.094 | 0.786 |
| GenCC | GeneFacet (GO+tissue+cell type) | 232 | 0.167 | 0.330 | 0.089 | 0.784 |
| GenCC | GeneFacet (GO only; standard selection) | 225 | 0.175 | 0.331 | 0.098 | 0.780 |
| GenCC | GeneFacet (mismatched context) | 232 | 0.167 | 0.310 | 0.092 | 0.755 |
| GenCC | Global backbone | 232 | 0.130 | 0.267 | 0.070 | 0.746 |
| GenCC | Node2Vec | 232 | 0.008 | 0.035 | 0.004 | 0.525 |
| GenCC | Onto2Vec | 232 | 0.039 | 0.098 | 0.020 | 0.542 |
| GenCC | Random | 232 | 0.007 | 0.029 | 0.003 | 0.498 |
| GenCC | scGPT token embedding | 232 | 0.147 | 0.263 | 0.085 | 0.715 |
| GWAS | ESM-2 | 4675 | 0.023 | 0.062 | 0.018 | 0.556 |
| GWAS | Gene2Vec | 4675 | 0.020 | 0.060 | 0.016 | 0.575 |
| GWAS | Geneformer token embedding | 4675 | 0.023 | 0.062 | 0.019 | 0.555 |
| GWAS | GeneFacet (IC-ORA+cell type) | 4675 | 0.026 | 0.074 | 0.019 | 0.587 |
| GWAS | GeneFacet (GO+tissue+cell type) | 4675 | 0.025 | 0.074 | 0.019 | 0.586 |

Table S11 – continued

| Source | Scorer | $n$ | R@100 | R@500 | NDCG@100 | AUROC |
|---|---|---|---|---|---|---|
| GWAS | GeneFacet (GO only; standard selection) | 4295 | 0.031 | 0.082 | 0.024 | 0.587 |
| GWAS | GeneFacet (mismatched context) | 4675 | 0.025 | 0.070 | 0.019 | 0.583 |
| GWAS | Global backbone | 4675 | 0.018 | 0.058 | 0.014 | 0.549 |
| GWAS | Node2Vec | 4675 | 0.008 | 0.036 | 0.006 | 0.521 |
| GWAS | Onto2Vec | 4675 | 0.012 | 0.035 | 0.009 | 0.448 |
| GWAS | Random | 4675 | 0.006 | 0.030 | 0.004 | 0.500 |
| GWAS | scGPT token embedding | 4675 | 0.031 | 0.082 | 0.029 | 0.563 |
| HPO | ESM-2 | 6307 | 0.024 | 0.070 | 0.017 | 0.572 |
| HPO | Gene2Vec | 6307 | 0.023 | 0.073 | 0.017 | 0.601 |
| HPO | Geneformer token embedding | 6307 | 0.030 | 0.082 | 0.022 | 0.571 |
| HPO | GeneFacet (IC-ORA+cell type) | 6307 | 0.053 | 0.143 | 0.037 | 0.671 |
| HPO | GeneFacet (GO+tissue+cell type) | 6307 | 0.051 | 0.141 | 0.035 | 0.673 |
| HPO | GeneFacet (GO only; standard selection) | 6107 | 0.053 | 0.137 | 0.037 | 0.656 |
| HPO | GeneFacet (mismatched context) | 6307 | 0.050 | 0.125 | 0.034 | 0.662 |
| HPO | Global backbone | 6307 | 0.035 | 0.103 | 0.024 | 0.615 |
| HPO | Node2Vec | 6307 | 0.011 | 0.047 | 0.011 | 0.550 |
| HPO | Onto2Vec | 6307 | 0.013 | 0.039 | 0.008 | 0.422 |
| HPO | Random | 6307 | 0.006 | 0.029 | 0.005 | 0.499 |
| HPO | scGPT token embedding | 6307 | 0.050 | 0.110 | 0.042 | 0.588 |
| Orphanet | ESM-2 | 269 | 0.068 | 0.152 | 0.040 | 0.635 |
| Orphanet | Gene2Vec | 269 | 0.054 | 0.144 | 0.024 | 0.678 |
| Orphanet | Geneformer token embedding | 269 | 0.076 | 0.185 | 0.037 | 0.687 |
| Orphanet | GeneFacet (IC-ORA+cell type) | 269 | 0.178 | 0.346 | 0.097 | 0.792 |
| Orphanet | GeneFacet (GO+tissue+cell type) | 269 | 0.171 | 0.335 | 0.093 | 0.792 |
| Orphanet | GeneFacet (GO only; standard selection) | 263 | 0.176 | 0.331 | 0.099 | 0.776 |
| Orphanet | GeneFacet (mismatched context) | 269 | 0.168 | 0.307 | 0.094 | 0.766 |

Table S11 – continued

| Source | Scorer | $n$ | R@100 | R@500 | NDCG@100 | AUROC |
|---|---|---|---|---|---|---|
| Orphanet | Global backbone | 269 | 0.133 | 0.269 | 0.072 | 0.751 |
| Orphanet | Node2Vec | 269 | 0.010 | 0.043 | 0.005 | 0.545 |
| Orphanet | Onto2Vec | 269 | 0.052 | 0.118 | 0.027 | 0.553 |
| Orphanet | Random | 269 | 0.006 | 0.028 | 0.002 | 0.500 |
| Orphanet | scGPT token embedding | 269 | 0.130 | 0.246 | 0.077 | 0.705 |
| Genomics England panels | ESM-2 | 14 | 0.026 | 0.084 | 0.019 | 0.591 |
| Genomics England panels | Gene2Vec | 14 | 0.030 | 0.103 | 0.019 | 0.632 |
| Genomics England panels | Geneformer token embedding | 14 | 0.041 | 0.106 | 0.030 | 0.606 |
| Genomics England panels | GeneFacet (IC-ORA+cell type) | 14 | 0.058 | 0.164 | 0.034 | 0.712 |
| Genomics England panels | GeneFacet (GO+tissue+cell type) | 14 | 0.055 | 0.162 | 0.034 | 0.711 |
| Genomics England panels | GeneFacet (GO only; standard selection) | 14 | 0.053 | 0.155 | 0.032 | 0.696 |
| Genomics England panels | GeneFacet (mismatched context) | 14 | 0.052 | 0.134 | 0.032 | 0.692 |
| Genomics England panels | Global backbone | 14 | 0.036 | 0.121 | 0.022 | 0.665 |
| Genomics England panels | Node2Vec | 14 | 0.011 | 0.053 | 0.008 | 0.569 |
| Genomics England panels | Onto2Vec | 14 | 0.018 | 0.058 | 0.011 | 0.466 |
| Genomics England panels | Random | 14 | 0.010 | 0.033 | 0.006 | 0.497 |

Table S11 – continued

| Source | Scorer | $n$ | R@100 | R@500 | NDCG@100 | AUROC |
|---|---|---|---|---|---|---|
| Genomics England panels | scGPT token embedding | 14 | 0.073 | 0.148 | 0.062 | 0.629 |
| PheWAS | ESM-2 | 1358 | 0.012 | 0.052 | 0.012 | 0.550 |
| PheWAS | Gene2Vec | 1358 | 0.010 | 0.043 | 0.009 | 0.575 |
| PheWAS | Geneformer token embedding | 1358 | 0.006 | 0.028 | 0.006 | 0.541 |
| PheWAS | GeneFacet (IC-ORA+cell type) | 1358 | 0.007 | 0.038 | 0.007 | 0.567 |
| PheWAS | GeneFacet (GO+tissue+cell type) | 1358 | 0.007 | 0.039 | 0.007 | 0.567 |
| PheWAS | GeneFacet (GO only; standard selection) | 1358 | 0.006 | 0.034 | 0.006 | 0.560 |
| PheWAS | GeneFacet (mismatched context) | 1358 | 0.010 | 0.043 | 0.009 | 0.566 |
| PheWAS | Global backbone | 1358 | 0.008 | 0.039 | 0.008 | 0.532 |
| PheWAS | Node2Vec | 1358 | 0.010 | 0.044 | 0.009 | 0.542 |
| PheWAS | Onto2Vec | 1358 | 0.005 | 0.023 | 0.004 | 0.410 |
| PheWAS | Random | 1358 | 0.006 | 0.030 | 0.006 | 0.501 |
| PheWAS | scGPT token embedding | 1358 | 0.014 | 0.057 | 0.014 | 0.543 |

Table S12: Paired source-specific retrieval comparisons for the reported 10% seed fraction.

| Source | Metric | Comparator | $n$ | $\Delta$ [95% CI] | BH $q$ | $d_z$ |
|---|---|---|---|---|---|---|
| ClinVar | R@100 | Global backbone | 716 | +0.0013 [-0.0005, 0.0035] | 0.627 | +0.05 |
| ClinVar | R@100 | Wrong context | 716 | -0.0009 [-0.0022, 0.0003] | 0.058 | -0.05 |
| ClinVar | R@100 | Geneformer | 716 | -0.0257 [-0.0307, -0.0206] | 1.04e-26 | -0.37 |
| ClinVar | R@100 | scGPT | 716 | -0.0439 [-0.0503, -0.0376] | 4.64e-49 | -0.51 |
| ClinVar | R@100 | Random | 716 | +0.0075 [0.0038, 0.0123] | 0.058 | +0.13 |
| ClinVar | NDCG@100 | Global backbone | 716 | +0.0008 [-0.0004, 0.0022] | 1.000 | +0.05 |

Table S12 – continued

| Source | Metric | Comparator | $n$ | $\Delta$ [95% CI] | BH $q$ | $d_z$ |
|---|---|---|---:|---:|---:|---:|
| ClinVar | NDCG@100 | Wrong context | 716 | +0.0000 [-0.0007, 0.0008] | 0.091 | +0.00 |
| ClinVar | NDCG@100 | Geneformer | 716 | -0.0133 [-0.0165, -0.0101] | 1.33e-24 | -0.31 |
| ClinVar | NDCG@100 | scGPT | 716 | -0.0331 [-0.0387, -0.0281] | 2.88e-51 | -0.44 |
| ClinVar | NDCG@100 | Random | 716 | +0.0042 [0.0019, 0.0071] | 0.055 | +0.11 |
| GenCC | R@100 | Global backbone | 232 | +0.0458 [0.0336, 0.0576] | 7.30e-13 | +0.48 |
| GenCC | R@100 | Wrong context | 232 | +0.0089 [0.0015, 0.0166] | 0.056 | +0.15 |
| GenCC | R@100 | Geneformer | 232 | +0.0871 [0.0581, 0.1174] | 8.66e-09 | +0.38 |
| GenCC | R@100 | scGPT | 232 | +0.0291 [-0.0024, 0.0603] | 0.083 | +0.12 |
| GenCC | R@100 | Random | 232 | +0.1688 [0.1421, 0.1959] | 7.16e-33 | +0.83 |
| GenCC | NDCG@100 | Global backbone | 232 | +0.0238 [0.0175, 0.0302] | 3.94e-13 | +0.48 |
| GenCC | NDCG@100 | Wrong context | 232 | +0.0016 [-0.0025, 0.0055] | 0.334 | +0.05 |
| GenCC | NDCG@100 | Geneformer | 232 | +0.0485 [0.0312, 0.0679] | 1.02e-07 | +0.34 |
| GenCC | NDCG@100 | scGPT | 232 | +0.0085 [-0.0117, 0.0303] | 0.341 | +0.05 |
| GenCC | NDCG@100 | Random | 232 | +0.0910 [0.0751, 0.1079] | 1.24e-33 | +0.70 |
| GWAS | R@100 | Global backbone | 4675 | +0.0075 [0.0069, 0.0081] | 4.20e-160 | +0.38 |
| GWAS | R@100 | Wrong context | 4675 | +0.0006 [0.0001, 0.0010] | 0.627 | +0.04 |
| GWAS | R@100 | Geneformer | 4675 | +0.0025 [0.0016, 0.0033] | 5.02e-17 | +0.08 |
| GWAS | R@100 | scGPT | 4675 | -0.0050 [-0.0066, -0.0034] | 2.44e-122 | -0.08 |
| GWAS | R@100 | Random | 4675 | +0.0199 [0.0182, 0.0215] | 0.00e+00 | +0.34 |

Table S12 – continued

| Source | Metric | Comparator | $n$ | $\Delta$ [95% CI] | BH $q$ | $d_z$ |
| --- | --- | --- | ---: | ---: | ---: | ---: |
| GWAS | NDCG@100 | Global backbone | 4675 | +0.0056 [0.0052, 0.0061] | 2.47e-166 | +0.39 |
| GWAS | NDCG@100 | Wrong context | 4675 | +0.0000 [-0.0003, 0.0003] | 0.059 | +0.00 |
| GWAS | NDCG@100 | Geneformer | 4675 | -0.0002 [-0.0009, 0.0005] | 7.77e-05 | -0.01 |
| GWAS | NDCG@100 | scGPT | 4675 | -0.0101 [-0.0118, -0.0085] | 7.33e-238 | -0.17 |
| GWAS | NDCG@100 | Random | 4675 | +0.0152 [0.0137, 0.0167] | 0.00e+00 | +0.29 |
| HPO | R@100 | Global backbone | 6307 | +0.0181 [0.0171, 0.0192] | 0.00e+00 | +0.41 |
| HPO | R@100 | Wrong context | 6307 | +0.0032 [0.0025, 0.0039] | 1.77e-34 | +0.11 |
| HPO | R@100 | Geneformer | 6307 | +0.0237 [0.0216, 0.0258] | 7.05e-232 | +0.28 |
| HPO | R@100 | scGPT | 6307 | +0.0034 [0.0010, 0.0058] | 4.00e-11 | +0.04 |
| HPO | R@100 | Random | 6307 | +0.0476 [0.0455, 0.0496] | 0.00e+00 | +0.54 |
| HPO | NDCG@100 | Global backbone | 6307 | +0.0133 [0.0127, 0.0139] | 0.00e+00 | +0.52 |
| HPO | NDCG@100 | Wrong context | 6307 | +0.0029 [0.0024, 0.0033] | 4.42e-34 | +0.15 |
| HPO | NDCG@100 | Geneformer | 6307 | +0.0150 [0.0137, 0.0162] | 1.19e-232 | +0.28 |
| HPO | NDCG@100 | scGPT | 6307 | -0.0049 [-0.0065, -0.0033] | 0.343 | -0.08 |
| HPO | NDCG@100 | Random | 6307 | +0.0324 [0.0312, 0.0337] | 0.00e+00 | +0.61 |
| Orphanet | R@100 | Global backbone | 269 | +0.0447 [0.0346, 0.0543] | 1.74e-17 | +0.52 |
| Orphanet | R@100 | Wrong context | 269 | +0.0100 [0.0030, 0.0166] | 0.003 | +0.18 |
| Orphanet | R@100 | Geneformer | 269 | +0.1017 [0.0749, 0.1291] | 4.61e-13 | +0.44 |
| Orphanet | R@100 | scGPT | 269 | +0.0478 [0.0185, 0.0764] | 2.90e-04 | +0.20 |

Table S12 – continued

| Source | Metric | Comparator | $n$ | $\Delta$ [95% CI] | BH $q$ | $d_z$ |
|---|---|---|---:|---:|---:|---:|
| Orphanet | R@100 | Random | 269 | +0.1717 [0.1457, 0.1971] | 6.96e-37 | +0.81 |
| Orphanet | NDCG@100 | Global backbone | 269 | +0.0246 [0.0191, 0.0303] | 1.63e-18 | +0.53 |
| Orphanet | NDCG@100 | Wrong context | 269 | +0.0032 [-0.0002, 0.0065] | 0.042 | +0.11 |
| Orphanet | NDCG@100 | Geneformer | 269 | +0.0597 [0.0432, 0.0771] | 1.24e-13 | +0.42 |
| Orphanet | NDCG@100 | scGPT | 269 | +0.0202 [0.0016, 0.0397] | 0.017 | +0.13 |
| Orphanet | NDCG@100 | Random | 269 | +0.0943 [0.0788, 0.1094] | 9.30e-38 | +0.70 |
| Genomics England panels | R@100 | Global backbone | 14 | +0.0214 [0.0054, 0.0375] | 0.033 | +0.68 |
| Genomics England panels | R@100 | Wrong context | 14 | +0.0057 [-0.0039, 0.0169] | 0.604 | +0.27 |
| Genomics England panels | R@100 | Geneformer | 14 | +0.0169 [-0.0172, 0.0530] | 0.307 | +0.24 |
| Genomics England panels | R@100 | scGPT | 14 | -0.0154 [-0.0754, 0.0319] | 0.701 | -0.15 |
| Genomics England panels | R@100 | Random | 14 | +0.0476 [0.0255, 0.0714] | 5.34e-04 | +1.01 |
| Genomics England panels | NDCG@100 | Global backbone | 14 | +0.0127 [0.0040, 0.0212] | 0.042 | +0.72 |
| Genomics England panels | NDCG@100 | Wrong context | 14 | +0.0026 [-0.0026, 0.0095] | 1.000 | +0.21 |
| Genomics England panels | NDCG@100 | Geneformer | 14 | +0.0040 [-0.0175, 0.0263] | 0.807 | +0.09 |
| Genomics England panels | NDCG@100 | scGPT | 14 | -0.0280 [-0.0840, 0.0107] | 0.733 | -0.28 |

Table S12 – continued

| Source | Metric | Comparator | $n$ | $\Delta$ [95% CI] | BH $q$ | $d_z$ |
|---|---|---|---:|---:|---:|---:|
| Genomics England panels | NDCG@100 | Random | 14 | +0.0289 [0.0158, 0.0422] | 5.83e-04 | +1.13 |
| PheWAS | R@100 | Global backbone | 1358 | -0.0013 [-0.0016, -0.0010] | 1.47e-14 | -0.23 |
| PheWAS | R@100 | Wrong context | 1358 | -0.0026 [-0.0028, -0.0023] | 3.63e-68 | -0.51 |
| PheWAS | R@100 | Geneformer | 1358 | +0.0013 [0.0010, 0.0016] | 5.77e-19 | +0.26 |
| PheWAS | R@100 | scGPT | 1358 | -0.0069 [-0.0073, -0.0065] | 2.52e-149 | -0.89 |
| PheWAS | R@100 | Random | 1358 | +0.0011 [0.0008, 0.0013] | 3.36e-13 | +0.23 |
| PheWAS | NDCG@100 | Global backbone | 1358 | -0.0010 [-0.0013, -0.0007] | 6.55e-09 | -0.17 |
| PheWAS | NDCG@100 | Wrong context | 1358 | -0.0024 [-0.0027, -0.0021] | 3.17e-57 | -0.45 |
| PheWAS | NDCG@100 | Geneformer | 1358 | +0.0011 [0.0008, 0.0014] | 4.94e-13 | +0.21 |
| PheWAS | NDCG@100 | scGPT | 1358 | -0.0074 [-0.0078, -0.0069] | 7.51e-148 | -0.86 |
| PheWAS | NDCG@100 | Random | 1358 | +0.0010 [0.0007, 0.0013] | 1.70e-09 | +0.20 |

The source-balanced subset samples 50 sets from each of six sources and all 14 panels (314 sets, sampling seed 12345) and repeats the comparison of IC-ORA+cell type, mismatched context and the global backbone across the three checkpoints with five splits per set (Table S13). “Positive seeds” counts training runs with a contextual improvement.

*Variant- and association-derived sources.* Table S14 separates ClinVar copy-number regions from other ClinVar sets and relates performance on these positional sets to how strongly each representation places genomic neighbours together.

*Head transformation and query-specific context.* Table S15 splits the improvement of IC-ORA+cell type over the global backbone into the part also reached

Table S8: Direct context-composition evaluation across three independently trained checkpoints.

| Context | Panel silhouette | Panel $\Delta$ | HPO silhouette | HPO $\Delta$ |
| --- | ---: | ---: | ---: | ---: |
| Tissue | 0.278 ± 0.006 | 0.030 ± 0.003 | 0.121 ± 0.019 | 0.077 ± 0.013 |
| Cell type | 0.275 ± 0.013 | 0.027 ± 0.017 | 0.125 ± 0.008 | 0.080 ± 0.014 |
| GO | 0.455 ± 0.023 | 0.206 ± 0.029 | 0.201 ± 0.013 | 0.157 ± 0.017 |
| Tissue+GO | 0.450 ± 0.017 | 0.202 ± 0.023 | 0.189 ± 0.008 | 0.145 ± 0.014 |
| GO+cell type | 0.458 ± 0.014 | 0.210 ± 0.020 | 0.193 ± 0.008 | 0.149 ± 0.012 |
| Tissue+cell type | 0.275 ± 0.008 | 0.026 ± 0.014 | 0.128 ± 0.009 | 0.084 ± 0.014 |
| Tissue+GO+cell type | 0.467 ± 0.016 | 0.218 ± 0.022 | 0.195 ± 0.009 | 0.151 ± 0.014 |
| Mismatched context | 0.292 ± 0.005 | 0.043 ± 0.011 | 0.150 ± 0.006 | 0.105 ± 0.009 |

Values are mean ± SD across checkpoints; deltas are relative to the global embedding within checkpoint. All seven non-empty modality combinations were evaluated. Cell-type-only context was available for 55 of 60 HPO phenotypes; all other rows used 15 panels or 60 phenotypes.

with a mismatched context and the part that requires the query's own context, by number of seeds and by source.

*GO-semantic references across sources.* Resnik and Lin were added to the source-balanced subset with identical splits (Table S16).

### 6. Annotation recovery

Each mask removes the evaluated gene–GO edges in both directions before either model stage is trained. The retained annotated genes of a target term are the seeds, the term is the only context token, and candidates are ranked against the normalized seed centroid with seeds excluded. Resnik and Lin use the masked annotation file and score a gene by the best semantic match between the target term and its remaining biological-process annotations. Table S17 summarizes the three masks, which vary masking and training seeds together.

### 7. Retrospective validation with PanelApp version history

The reference version of each panel is the latest PanelApp version released on or before 4 November 2024, the date of the GO annotation file used to build the graph. Versions were identified by probing their release dates directly, because the PanelApp activity log lists versions that cannot be retrieved for

Table S9: Genomics England panel retrieval across three independently trained checkpoints.

| Seeds | Scorer | R@100 | R@500 | AUROC |
| ---: | :--- | ---: | ---: | ---: |
| 5 | GeneFacet (IC-ORA+cell type) | 0.078 ± 0.009 | 0.208 ± 0.013 | 0.736 ± 0.003 |
| 5 | GeneFacet (mismatched context) | 0.060 ± 0.003 | 0.164 ± 0.011 | 0.710 ± 0.003 |
| 5 | Global backbone | 0.052 ± 0.003 | 0.146 ± 0.007 | 0.687 ± 0.005 |
| 10 | GeneFacet (IC-ORA+cell type) | 0.108 ± 0.011 | 0.240 ± 0.015 | 0.755 ± 0.002 |
| 10 | GeneFacet (mismatched context) | 0.074 ± 0.006 | 0.169 ± 0.020 | 0.712 ± 0.002 |
| 10 | Global backbone | 0.057 ± 0.010 | 0.157 ± 0.003 | 0.695 ± 0.004 |
| 20 | GeneFacet (IC-ORA+cell type) | 0.070 ± 0.005 | 0.195 ± 0.008 | 0.767 ± 0.007 |
| 20 | GeneFacet (mismatched context) | 0.024 ± 0.007 | 0.094 ± 0.003 | 0.681 ± 0.003 |
| 20 | Global backbone | 0.036 ± 0.003 | 0.106 ± 0.004 | 0.688 ± 0.004 |

Values are mean ± SD across checkpoints after averaging repeated splits within each panel.

some panels. Seeds are the green gene entities of that version; short-tandem-repeat and region entities are not used. Table S18 lists the versions and the number of seeds and targets per panel. Nine panels gained no eligible gene after the snapshot. Two further targets, *ABCD1* (congenital adrenal hypoplasia) and *FLNA* (pulmonary arterial hypertension), are X-linked and absent from the graph.

Table S19 reports the rank of every target. The per-target null pool contains every non-seed, non-target gene within $\pm 20\%$ of the target's number of GO annotations that shares no GO term annotated to at most 1% of graph genes with it; its median size is about 2,000 genes (range 42–4,588, the smallest belonging to the heavily annotated *VCP*). The permutation test of the main text replaces every target by a random member of its own pool, ranked by the same panel scores, 10,000 times; the panel-level test compares the mean log rank of a panel's targets with the same statistic for these replicates, so that targets sharing a query are not treated as independent. Tied scores receive mid-ranks.

### 8. Tissue tokens and stress tests

*Tissue-specific retrieval.* Each GTEx tissue defines a gene set of up to 100 genes whose highest expression is in that tissue (specificity $\tau \geq 0.5$, $\log \mathrm{TPM} \geq 1$), giving 38 sets with at least 30 genes. At five seeds, the contextual pipeline raises Recall@100 above the global backbone (0.041 versus 0.037) and above

Table S10: Genomics England panel retrieval on all evaluable panels and on the 9 panels evaluable at every seed-set size (primary checkpoint).

| Scorer | Panels | R@100 (5 seeds) | R@100 (10 seeds) | R@100 (20 seeds) |
|---|---:|---:|---:|---:|
| GeneFacet (IC-ORA+cell type) | all | 0.080 | 0.110 | 0.080 |
| GeneFacet (IC-ORA+cell type) | common 9 | 0.036 | 0.051 | 0.080 |
| GeneFacet (mismatched context) | all | 0.063 | 0.063 | 0.024 |
| GeneFacet (mismatched context) | common 9 | 0.031 | 0.032 | 0.024 |
| Global backbone | all | 0.051 | 0.051 | 0.034 |
| Global backbone | common 9 | 0.029 | 0.035 | 0.034 |
| scGPT token embedding | all | 0.107 | 0.131 | 0.071 |
| scGPT token embedding | common 9 | 0.041 | 0.053 | 0.071 |
| Geneformer token embedding | all | 0.068 | 0.092 | 0.038 |
| Geneformer token embedding | common 9 | 0.025 | 0.038 | 0.038 |
| Gene2Vec | all | 0.041 | 0.046 | 0.038 |
| Gene2Vec | common 9 | 0.017 | 0.024 | 0.038 |
| ESM-2 | all | 0.025 | 0.012 | 0.004 |
| ESM-2 | common 9 | 0.010 | 0.008 | 0.004 |
| Resnik (GO reference) | all | 0.210 | 0.235 | 0.186 |
| Resnik (GO reference) | common 9 | 0.112 | 0.167 | 0.186 |
| Lin (GO reference) | all | 0.172 | 0.191 | 0.137 |
| Lin (GO reference) | common 9 | 0.086 | 0.133 | 0.137 |

All evaluable: 14 panels with 5 seeds, 14 panels with 10 seeds, 9 panels with 20 seeds. At least two held-out genes are required; the minimum held-out count is 2 with 10 seeds. The five panels without enough genes for 20 seeds are the smallest and among the easiest, so means over all evaluable panels are not comparable across seed-set sizes.

mismatched context (0.036), and it does so at ten and twenty seeds as well; AUROC is lower than for the global backbone. Single-cell foundation-model embeddings, trained on expression, are the strongest scorers for this expression-defined task (Table S20).

*Context tokens.* Table S21 compares how distinct tissue, cell-type and GO-term tokens are before and after the backbone. Tissues, linked to almost every gene, collapse to nearly identical embeddings, whereas cell types and GO terms remain distinct.

*Annotation depletion.* GO annotations were removed from 2,100 genes enriched for low annotation coverage, the model was retrained, and candidates were ranked within this 2,100-gene pool for 60 HPO and eight panel sets. At five seeds, contextual Recall@100 is lower than global recall: 0.045 versus 0.051 for HPO and 0.083 versus 0.097 for panels (Table S22; rows count repeated splits). Conditioning therefore helps recover individual missing annotations but not to rank genes whose functional information has been largely removed.

Table S13: Source-balanced Recall@100 across three independently trained checkpoints.

| Source | IC-ORA+cell type | Wrong context | Global | $\Delta$ vs. global | Positive seeds |
|---|---|---|---|---|---|
| ClinVar | 0.0112 ± 0.0023 | 0.0121 ± 0.0049 | 0.0067 ± 0.0028 | 0.0045 ± 0.0048 | 3/3 |
| GenCC | 0.1933 ± 0.0083 | 0.1785 ± 0.0060 | 0.1473 ± 0.0061 | 0.0461 ± 0.0128 | 3/3 |
| GWAS | 0.0229 ± 0.0012 | 0.0239 ± 0.0016 | 0.0145 ± 0.0016 | 0.0084 ± 0.0028 | 3/3 |
| HPO | 0.0489 ± 0.0062 | 0.0395 ± 0.0031 | 0.0331 ± 0.0030 | 0.0158 ± 0.0046 | 3/3 |
| Orphanet | 0.1525 ± 0.0046 | 0.1441 ± 0.0051 | 0.0927 ± 0.0102 | 0.0599 ± 0.0099 | 3/3 |
| Genomics England panels | 0.0662 ± 0.0008 | 0.0507 ± 0.0039 | 0.0473 ± 0.0094 | 0.0189 ± 0.0100 | 3/3 |
| PheWAS | 0.0076 ± 0.0005 | 0.0112 ± 0.0005 | 0.0078 ± 0.0020 | -0.0003 ± 0.0017 | 2/3 |

The same 50 sets per source were used for each checkpoint, except that all 14 Genomics England panels were retained. Positive seeds counts checkpoints for which IC-ORA+cell type exceeded the global embedding.

Table S14: Variant- and association-derived gene sets: Recall@100 (AUROC) by stratum, and how strongly each representation places genomic neighbours together.

| Stratum | Sets | IC-ORA+cell type | Global backbone | scGPT | Geneformer | Gene2Vec | ESM-2 |
|---|---|---|---|---|---|---|---|
| ClinVar, copy-number regions | 610 | 0.010 (0.52) | 0.010 (0.51) | 0.051 (0.64) | 0.038 (0.64) | 0.017 (0.60) | 0.025 (0.60) |
| ClinVar, other variants | 106 | 0.033 (0.57) | 0.023 (0.56) | 0.090 (0.65) | 0.045 (0.66) | 0.031 (0.63) | 0.049 (0.60) |
| GWAS | 4,675 | 0.026 (0.59) | 0.018 (0.55) | 0.031 (0.56) | 0.023 (0.56) | 0.020 (0.58) | 0.023 (0.56) |
| PheWAS | 1,358 | 0.007 (0.57) | 0.008 (0.53) | 0.014 (0.54) | 0.006 (0.54) | 0.010 (0.58) | 0.012 (0.55) |
| Neighbours within 1 Mb vs random pairs | – | – | 0.55 | 0.62 | 0.60 | 0.58 | 0.53 |

ClinVar copy-number regions are sets named by a GRCh37 cytoband and coordinate interval, i.e. contiguous genes. Last row: AUROC for separating gene pairs within 1 Mb on the same chromosome (GRCh38) from random pairs by embedding cosine similarity; shown for the global embedding.

Table S15: Recall@100 in the 13,571-set benchmark by number of seed genes and by source: global backbone, head with mismatched context and head with seed-derived context.

| Queries | Sets | Global backbone | Mismatched context | IC-ORA+cell type | Context − mismatched | Context-specific share |
|---|---|---|---|---|---|---|
| 2 seeds | 7,071 | 0.041 | 0.056 | 0.059 | +0.003 | 15% |
| 3 seeds | 1,068 | 0.025 | 0.035 | 0.034 | -0.001 | – |
| 4-5 seeds | 1,303 | 0.021 | 0.031 | 0.031 | 0.000 | – |
| 6-10 seeds | 2,387 | 0.013 | 0.017 | 0.017 | 0.000 | – |
| 11-20 seeds | 1,272 | 0.012 | 0.016 | 0.018 | +0.002 | 34% |
| 21-50 seeds | 470 | 0.011 | 0.014 | 0.021 | +0.007 | 73% |
| All queries | 13,571 | 0.029 | 0.040 | 0.042 | +0.002 | 14% |
| ClinVar | 716 | 0.012 | 0.014 | 0.013 | -0.001 | – |
| GenCC | 232 | 0.130 | 0.167 | 0.176 | +0.009 | 19% |
| GWAS | 4,675 | 0.018 | 0.025 | 0.026 | +0.001 | 7% |
| HPO | 6,307 | 0.035 | 0.050 | 0.053 | +0.003 | 17% |
| Orphanet | 269 | 0.133 | 0.168 | 0.178 | +0.010 | 22% |
| Genomics England panels | 14 | 0.036 | 0.052 | 0.058 | +0.006 | 27% |
| PheWAS | 1,358 | 0.008 | 0.010 | 0.007 | -0.003 | – |

Context-specific share: (IC-ORA+cell type − mismatched) / (IC-ORA+cell type − global), the part of the head's improvement that requires the query's own context; the remainder is reached by the learned transformation with any context. Shares are shown only where the head improves on both the backbone and the mismatched control.

Table S16: Recall@100 on the 314-set source-balanced subset, including the GO-semantic references (identical splits for all scorers; primary checkpoint).

| Source | IC-ORA+cell type | Mismatched | Global backbone | scGPT | Geneformer | Resnik | Lin |
|---|---|---|---|---|---|---|---|
| ClinVar | 0.011 | 0.008 | 0.006 | 0.051 | 0.043 | 0.012 | 0.012 |
| GenCC | 0.188 | 0.174 | 0.145 | 0.127 | 0.078 | 0.345 | 0.329 |
| GWAS | 0.021 | 0.020 | 0.016 | 0.034 | 0.024 | 0.050 | 0.036 |
| HPO | 0.047 | 0.042 | 0.034 | 0.047 | 0.040 | 0.102 | 0.090 |
| Orphanet | 0.150 | 0.154 | 0.112 | 0.129 | 0.056 | 0.302 | 0.282 |
| Genomics England panels | 0.062 | 0.058 | 0.047 | 0.072 | 0.040 | 0.167 | 0.136 |
| PheWAS | 0.007 | 0.011 | 0.008 | 0.012 | 0.006 | 0.013 | 0.010 |
| All (source-weighted) | 0.070 | 0.067 | 0.052 | 0.067 | 0.041 | 0.142 | 0.128 |

Fifty sets per source and all 14 panels, 10% seed fraction, five splits per set. Resnik and Lin read the GO hierarchy and information content directly from the annotation file.

Table S17: GO-annotation recovery across three independently masked graphs and retrained checkpoints.

| Scorer | R@100 | R@500 | NDCG@100 | AUROC |
|---|---|---|---|---|
| GeneFacet | 0.183 ± 0.009 | 0.407 ± 0.008 | 0.099 ± 0.003 | 0.877 ± 0.004 |
| Global backbone | 0.134 ± 0.001 | 0.315 ± 0.009 | 0.071 ± 0.002 | 0.824 ± 0.007 |
| scGPT token embedding | 0.089 ± 0.001 | 0.194 ± 0.002 | 0.052 ± 0.001 | 0.687 ± 0.003 |
| Geneformer token embedding | 0.065 ± 0.001 | 0.137 ± 0.001 | 0.040 ± 0.001 | 0.652 ± 0.000 |
| Gene2Vec | 0.064 ± 0.000 | 0.168 ± 0.004 | 0.034 ± 0.001 | 0.708 ± 0.001 |
| ESM-2 | 0.081 ± 0.004 | 0.162 ± 0.002 | 0.049 ± 0.003 | 0.656 ± 0.004 |
| Resnik (GO reference) | 0.218 ± 0.002 | 0.416 ± 0.005 | 0.110 ± 0.002 | 0.801 ± 0.001 |
| Lin (GO reference) | 0.213 ± 0.006 | 0.411 ± 0.003 | 0.106 ± 0.001 | 0.804 ± 0.000 |
| Random | 0.006 ± 0.000 | 0.028 ± 0.002 | 0.003 ± 0.000 | 0.500 ± 0.001 |

Values are mean ± SD across mask/training seeds. Each mask hid 9,325 gene–term pairs across 922 terms. External embeddings were learned without GO annotations and are scored by seed centroid. Resnik and Lin directly query GO information content and are GO-based reference methods.

Table S18: PanelApp versions used for retrospective validation (snapshot: 4 November 2024).

| Panel | Snapshot version | Released | Current version | Released | Seeds in graph | Targets in graph |
|---|---|---|---|---|---|---|
| Amelogenesis imperfecta | 3.9 | 2024-06-26 | 4.40 | 2026-10-05 | 28 | 4 |
| Amyotrophic lateral sclerosis/motor neuron disease | 1.73 | 2024-09-24 | 1.75 | 2026-06-26 | 21 | 0 |
| Breast cancer pertinent cancer susceptibility | 2.12 | 2024-05-02 | 2.17 | 2026-03-11 | 4 | 0 |
| Colorectal cancer pertinent cancer susceptibility | 1.0 | 2017-11-05 | 1.1 | 2025-10-13 | 13 | 0 |
| Congenital adrenal hypoplasia | 3.11 | 2024-04-10 | 5.6 | 2026-08-12 | 13 | 1 |
| Congenital hypothyroidism | 2.18 | 2023-11-30 | 4.1 | 2026-08-12 | 26 | 0 |
| Early onset dystonia | 1.147 | 2023-12-05 | 1.152 | 2025-11-23 | 52 | 0 |
| Epidermolysis bullosa | 1.11 | 2022-10-10 | 1.12 | 2025-11-23 | 19 | 0 |
| Familial breast cancer | 1.20 | 2023-07-05 | 1.28 | 2025-11-23 | 10 | 2 |
| Familial cicatricial alopecia | 1.5 | 2022-06-08 | 1.6 | 2025-11-23 | 0 | 0 |
| Familial non syndromic congenital heart disease | 1.86 | 2024-06-04 | 1.90 | 2025-11-23 | 23 | 0 |
| Osteogenesis imperfecta | 4.7 | 2024-07-23 | 6.8 | 2026-08-12 | 32 | 2 |
| Parkinson Disease and Complex Parkinsonism | 1.126 | 2024-08-29 | 1.128 | 2025-11-23 | 33 | 0 |
| Pigmentary skin disorders | 3.12 | 2024-04-24 | 5.18 | 2026-10-02 | 95 | 4 |
| Pulmonary arterial hypertension | 3.6 | 2024-06-27 | 4.15 | 2026-08-12 | 11 | 3 |
| Severe early-onset obesity | 4.10 | 2023-10-26 | 7.1 | 2026-08-12 | 29 | 3 |

Table S19: Rank of each retrospective-validation target among the non-seed genes of its panel (1 is best).

| Panel | Gene | Type | Status at snapshot | GO terms | IC-ORA+cell type | Global backbone | scGPT | Resnik | Lin |
|---|---:|---:|---:|---:|---:|---:|---:|---:|---:|
| Amelogenesis imperfecta | *ALPL* | Discovery | absent | 19 | 314 | 2,242 | 8,220 | 565 | 811 |
| Amelogenesis imperfecta | *AIRE* | Discovery | absent | 19 | 983 | 9,577 | 3,390 | 5,350 | 5,088 |
| Amelogenesis imperfecta | *NECTIN4* | Discovery | absent | 9 | 12,832 | 808 | 4,005 | 9,960 | 7,770 |
| Pigmentary skin disorders | *DNA2* | Discovery | absent | 34 | 539 | 13,001 | 338 | 281 | 1,009 |
| Pigmentary skin disorders | *CRIPT* | Discovery | absent | 14 | 11,494 | 7,433 | 8,399 | 5,261 | 5,617 |
| Pulmonary arterial hypertension | *VCP* | Discovery | absent | 80 | 3,195 | 9,186 | 10,599 | 2,605 | 3,064 |
| Severe early-onset obesity | *STX16* | Discovery | absent | 23 | 3,484 | 6,802 | 8,061 | 4,606 | 4,126 |
| Amelogenesis imperfecta | *PLXNB2* | Promotion | amber | 25 | 4,874 | 3,818 | 4,345 | 990 | 737 |
| Congenital adrenal hypoplasia | *CYP11B2* | Promotion | amber | 21 | 6,799 | 14,814 | 6 | 17 | 991 |
| Familial breast cancer | *BARD1* | Promotion | red | 41 | 106 | 431 | 3,442 | 27 | 5 |
| Familial breast cancer | *CDH1* | Promotion | red | 42 | 11,412 | 8,523 | 12,808 | 2,314 | 2,413 |
| Osteogenesis imperfecta | *WNT11* | Promotion | amber | 26 | 432 | 3,148 | 930 | 40 | 219 |
| Osteogenesis imperfecta | *KIF5B* | Promotion | amber | 30 | 1,424 | 1,381 | 13,289 | 4,306 | 5,822 |
| Pigmentary skin disorders | *BLM* | Promotion | red | 63 | 68 | 9,342 | 1,772 | 115 | 126 |
| Pigmentary skin disorders | *LMNA* | Promotion | amber | 33 | 750 | 587 | 14,729 | 947 | 1,119 |
| Pulmonary arterial hypertension | *ABCC8* | Promotion | amber | 15 | 13,844 | 14,767 | 4,959 | 1,381 | 2,061 |
| Pulmonary arterial hypertension | *SARS2* | Promotion | amber | 10 | 16,368 | 16,265 | 12,335 | 14,601 | 15,269 |
| Severe early-onset obesity | *ADCY3* | Promotion | amber | 16 | 1,700 | 4,028 | 2,839 | 3,832 | 3,784 |
| Severe early-onset obesity | *DYRK1B* | Promotion | amber | 10 | 5,880 | 4,950 | 3,652 | 3,855 | 2,358 |

Targets outside the graph (X-linked): ABCD1, FLNA.

Table S20: Tissue-specific retrieval at five seeds: mean over 38 GTEx-derived tissue gene sets.

| Scorer | R@100 | NDCG@100 | AUROC |
|---|---:|---:|---:|
| GeneFacet (IC-ORA+cell type) | 0.041 | 0.044 | 0.633 |
| GeneFacet (mismatched context) | 0.036 | 0.039 | 0.583 |
| Global backbone | 0.037 | 0.038 | 0.676 |
| scGPT token embedding | 0.190 | 0.216 | 0.831 |
| Geneformer token embedding | 0.147 | 0.164 | 0.845 |
| Gene2Vec | 0.076 | 0.080 | 0.765 |
| Random | 0.006 | 0.005 | 0.504 |

Table S21: Distinctness of context tokens before (PubMedBERT features) and after the backbone.

| Node type | Space | Nodes | Mean cosine | Min. cosine | Effective dimension |
|---|---:|---:|---:|---:|---:|
| Tissue | input (PubMedBERT) | 45 | 0.228 | -0.097 | 21.5 |
| Tissue | backbone output | 45 | 0.991 | 0.972 | 7.5 |
| Cell type | input (PubMedBERT) | 3000 | 0.264 | -0.183 | 47.6 |
| Cell type | backbone output | 3000 | 0.184 | -0.156 | 34.0 |
| GO term | input (PubMedBERT) | 3000 | 0.180 | -0.252 | 51.9 |
| GO term | backbone output | 3000 | 0.170 | -0.146 | 34.6 |

Mean and minimum off-diagonal cosine similarity among nodes of each type (cell types and GO terms subsampled to 3,000) and participation ratio of the centred embeddings.

Table S22: Discovery-gene holdout at five seeds within the 2,100-gene discovery candidate pool.

| Source | Scorer | Rows | R@100 | NDCG@100 | AUROC |
|:---|---:|---:|---:|---:|---:|
| HPO | GeneFacet (IC-ORA+cell type) | 600 | 0.045 | 0.075 | 0.497 |
| HPO | GeneFacet (mismatched context) | 600 | 0.043 | 0.073 | 0.491 |
| HPO | Global backbone | 600 | 0.051 | 0.084 | 0.533 |
| HPO | Random | 600 | 0.048 | 0.078 | 0.501 |
| Panel | GeneFacet (IC-ORA+cell type) | 80 | 0.083 | 0.044 | 0.557 |
| Panel | GeneFacet (mismatched context) | 80 | 0.096 | 0.051 | 0.558 |
| Panel | Global backbone | 80 | 0.097 | 0.049 | 0.520 |
| Panel | Random | 80 | 0.046 | 0.028 | 0.489 |
